# RNA m^6^A Methylation at the Mutant Codon Regulates Drug Resistance of Missense p53 Proteins via YTHDF2 over CCAR2

**DOI:** 10.64898/2026.12.20.775529

**Authors:** Mohammad N Amin, Md Saqline Mostaq, Xinggui Shen, Xin Gu, Yunfeng Zhao, Mohamed Mohyeldin, Khalid El Sayed, Zhijun Liu, Lin Kang, Yong-Yu Liu

## Abstract

Mutations of tumor suppressor genes, such as *TP53* gene, highly express oncogenic mutant proteins and promote tumor progression and treatment failure. Understanding how cancer cells maintain the expression of mutant proteins with stress is highly demanded for control cancer. We report herewith *N^6^*-methyladenosine (m^6^A) at the mutant codon of p53 RNA (p53R273H or p53R248Q) regulates the expression of missense proteins so as promoting cancer drug resistance. In cancer cells carrying *TP53* R273H mutation, silencing METTL3 or inhibition of RNA methylation sensitized cancer cells to anticancer drugs. Suppressing m^6^A methylation of p53-mutant cancer cells diminished cancer stem cells, tumor sphere formation and sensitized tumor responsiveness to chemotherapy. Further mechanistic study in m^6^A-RNA methylation and m^6^A-RNA binding proteomics and the interactions of m^6^A readers with RNA codons revealed that m^6^A methylation at the mutant codon of transcripts maintained the expression of missense proteins via YTHDF2 over CCAR2. The present study for the first time, showed that the RNA-m^6^A methylation at the mutant codon (R273H as well as R248Q) of *TP53* mutations can selectively modulate mutant protein expression forward to cancer drug resistance. Conversely, inhibition of m^6^A methylation or YTHDF2 can overcome drug resistance of p53-mutant cancer cells.

## 1. Introduction

Point-mutated genes often produce missense proteins and that can alter cell fate. In cancer cells, missense proteins of tumor suppressor genes, such as *TP53* mutation, rebut the tumor suppressive function of wild-type p53 (wtp53) has and further execute oncogenic gain-of-function (GOF) [1–4]. *TP53* gene encodes p53 protein that acts as an essential tumor suppressor stabilizing the genome so as preventing neoplastic transformation in normal cells. However, *TP53* mutations are frequently detected in almost all cancer cases, particularly in metastatic malignancies or recurred cancers, such as those of ovaries and colon [5, 6]. Missense mutations at codons 175, 248, and 273, named as mutant hotspots, constitute more than 19% of all p53 genetic alterations [4, 7, 8]. Missense p53 mutants (mutp53), including *TP53* R273H or 248Q are causative of drug resistance and enriched cancer stem cells (CSCs), thus emerge as crucial therapeutic targets [9–13].

Mutant proteins of *TP53* are highly expressed in cancer cells and tumors with oncogenic stress and additional cell stresses. In addition to others, therapeutic agents, such as anticancer drugs, often upregulate expression of mutp53 via DNA damage, and the GOF of mutp53 turnback drives cancer cell resistance to therapies and promotes tumor progression [11, 12, 14, 15]. Recent studies indicate when cancer cells exposed to anticancer drugs, the responses of RNA *N*^6^-methyladenosine (m^6^A) methylation and ceramide glycosylation enhanced the expression of mutp53 and induced drug resistance in several types of cancer [9, 12, 16–18]. m^6^A methylation is the prevalent RNA modification and regulates the stability and translation of modified mRNAs in posttranscriptional process of eukaryotic cells [19–21]. In response to stress, m^6^A is dynamically regulated by its writer, methyltransferase components (METTL3, METTL14, and WTAP), erasers (demethylase, FTO, ALKBH5) and readers. m^6^A readers that recognize and bind to m^6^A-modified transcripts mediate the downstream signaling events [22, 23]. It has been reported that METTL3/4 complex enhances m^6^A methylation and modulates tumorigenesis and metastasis of cancer cells through m^6^A reader proteins contain YTH domain (YTH521-B homology) [24–26]. Among YTH domain-containing family proteins, YTHDC1-2 are nuclear m^6^A readers and mediate nuclear export and alternative splicing events [27, 28], while YTHDF1-3 are main cytoplasmic m^6^A readers in mammals and largely responsible for mediating both mRNA translation and degradation [29]. It is known that the recognition of m^6^A by YTHDF1 and YTHDF3 facilitates protein translation [30–32]. YTHDF2, a major m^6^A reader, was initially recognized for promoting mRNA decay [31], but is now also known to enhance translation by binding to m^6^A-mRNAs [32–35]. With m^6^A-mRNAs, YTHDF2 upregulated OCT4 expression and promoted liver cancer stem cells as well as cancer metastasis[33]. YTHDF2 stabilized MYC and VEGF transcripts and maintained these oncogene expressions in an m^6^A-dependent manner in glioblastoma stem cells [34].

Restoring the expression of wild-type protein or reactivating its original function in cells harboring mutated genes holds a promise to reendow these cells behaviors; however, it is obscure and less explored. Several studies indicate that suppression of RNA m^6^A methylation can sensitize cancer cells carrying *TP53 R273H* mutation to anticancer drugs or to boot natural killer cells-based immunity [9, 16, 36]. The transition of guanine (G) to adenosine (A) (G→A) and transversion of cytosine (C) to adenosine (A) (C→A), both can produce the pointed A-mutants, which are more common than other genetic alterations reported [37]. *TP53* R273H (-CAU-), as one example of the G→A transition, can be methylated by METTL3 in isogenic cell models [9]. It is still unclear what the role of m^6^A might play in modulating mutant protein expression. We investigate the potential role of m^6^A-RNA modification at the mutant codon (-CAU-) of *TP53* R273H as well as *TP53* R248Q (-CAG-) in mediating the expression of mutp53 proteins and the GOF in cell models of colon and breast cancer.

## 2. Results

### 2.1. m^6^A-Methylation Modulates Drug Resistance of p53 R273H Mutant Cancer Cells

*TP53* R273H mutation of cancer cells displayed GOF, including resistance to anticancer drugs and enriched CSCs [9, 36, 38, 39]. Exposure to drugs can enhance m^6^A-RNA methylation as well as DNA damages for enhancing p53 expression. We examined drug response of WiDr cells and MDA-MB-468 cells with inhibition of m^6^A-RNA methylation. WiDr cells, which carry homozygous p53R273H, were resistance to irinotecan (IRI) and oxaliplatin (Oxa), as compared with SW48 cells (wtp53). The IC_50_ values for IRI and Oxa in WiDr cells are approximately 9-fold and 4-fold (1.4 vs. 12.2 μM, 3.1 vs. 11.2; *p*<0.001) higher than SW48 cells (Figure 1A, 1B, 1D, Figure S1A, S1B). METTL3 is a key enzyme catalyzes RNA m^6^A methylation and Neplanocin A (NPC), as an irreversible inhibitor of *S*-adenosylhomocysteine (SAH) hydrolase, can suppress the methylation either DNA or RNA molecules [40, 41]. **S**ilencing METTL3 expression with siRNA-METTL3 (100 nM) or inhibiting RNA methylation with subtoxic concentration of neplanocin A (NPC, 100 nM, Figure 1C) remarkedly sensitized WiDr cells to IRI and Oxa, and the IC_50_ values decreased by approximately 2- to 3-fold, respectively (Figure 1A, 1B, 1D, Figure S1A, S1B). Breast cancer MDA-MB-468 (MDA-468) cells that harbor homozygous *TP53* R273H mutant also display resistance to doxorubicin (Dox), compared to MCF-7 cells carrying wtp53 (Figure 1E, 1F). Treatments of siRNA-METTL and NPC significantly re-sensitized MDA-MB-468 cells, rather than MCF-7 cells (wtp53). The IC_50_ values for Dox of MDA-MB-468 cells were decreased by approximately 3-fold (0.73 vs 2.5 μM, p<0.001) with siRNA-METTL3 and 2-fold (1.3 vs 2.5 μM, p<0.001) with subtoxic NPC treatments, respectively (Figure 1E, 1F, Figure S1C). These results indicate that RNA m^6^A methylation modulates drug resistance in *TP53* R273H cancer cells, in example of WiDr and MDA-MB-468 cell lines. Conversely, suppression of RNA methylation, either silencing METTL3 expression or inhibiting RNA methylation with NPC can effectively reverse drug resistance of these p53 R273H mutant cells.

**Figure 1.**
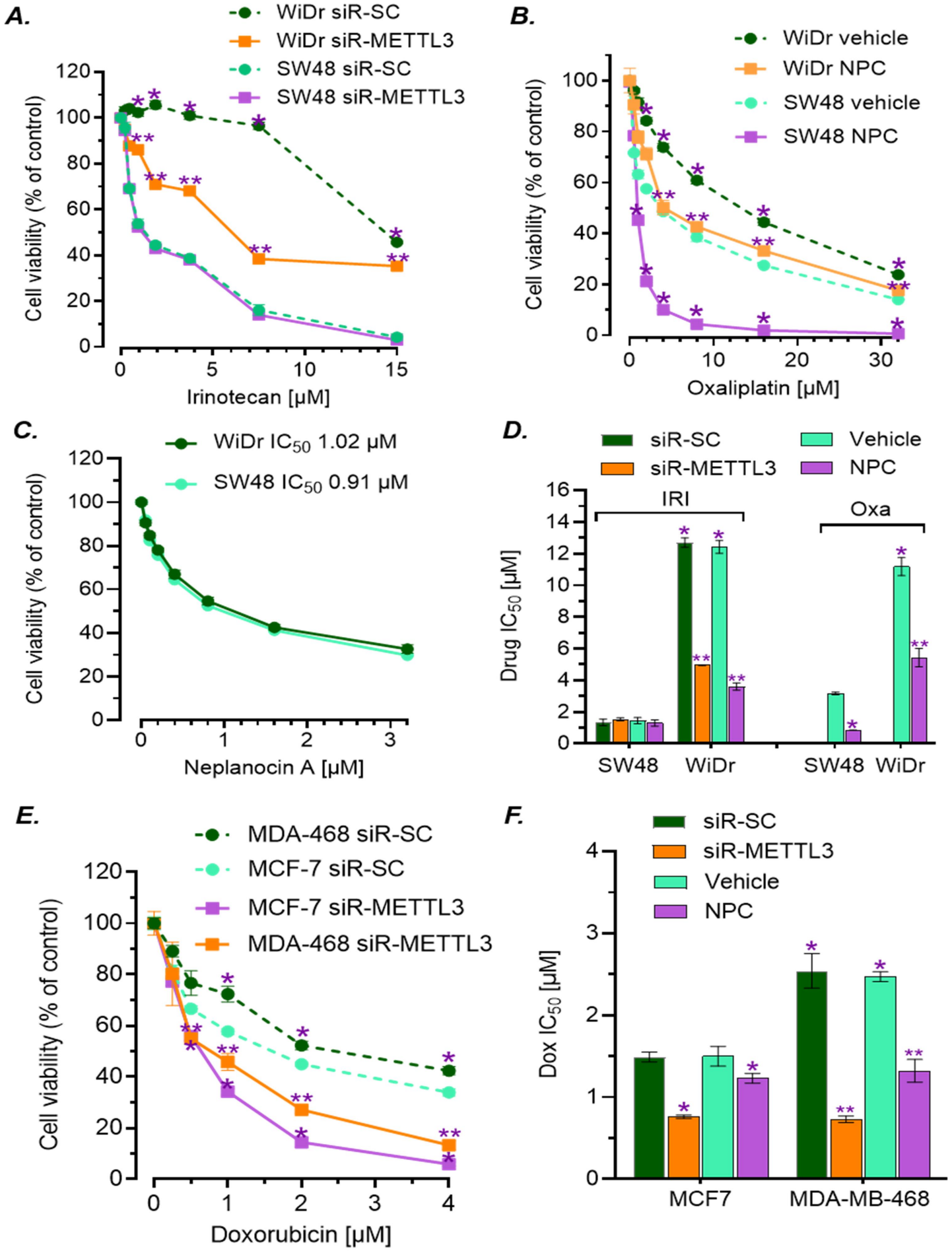
Effect of m^6^A Methylation on Drug Resistance of Cancer Cells. Cells of colon cancer (WiDr, p53 R273H; SW48, p53 wild-type) and breast cancer (MDA-MB-468, p53 R273H; MCF-7, p53 wild-type) were treated with siRNA-METTL3 (siR-METTL3, 100 nM) or neplanocin A (NPC, 100 nM) for 48 h, and then treated with each drug (irinotecan, IRI; oxaliplatin, Oxa; doxorubicin, Dox) for an additional 72 h. (A) Silencing METTL3 sensitizes WiDr cells to IRI. *, p<0.001 compared SW48 cells treated with siRNA scramble control (siR-SC). **, p<0.001 compared with WiDr cells treated with siR-SC. (B) Inhibition of RNA methylation sensitizes WiDr cells to Oxa. *, p<0.001 compared SW48 cells treated with vehicle. **, p<0.001 compared with WiDr cells treated with vehicle. (C) Influence of neplanocin A (NPC) on cell viability. Cells were treated with NPC alone in 5% FBS medium for 72 h. (D) IC50 values of WiDr and SW48 cells for anticancer drugs. *, p<0.001 compared with SW48 cells treated with siR-SC or vehicle; **, p<0.001 compared with WiDr cells treated with siR-SC or vehicle. (E) Silencing METTL3 sensitizes MDA-MB-468 breast cancer cells to Doxorubicin. *, p<0.001 compared MCF-7 cells treated with siR-SC. **, p<0.001 compared with MDA-MB-468 cells treated with siR-SC. (F) Effect of m^6^A methylation on the IC_50_ values for Doxorubicin in breast cancer cells. *, p<0.001 compared with MCF-7 cells treated with siR-SC or vehicle; **, p<0.001 compared with MDA-MB-468 cells treated with siR-SC or vehicle. All these experiments were performed in triplicate and repeated at least twice. All experiments for cell viability were performed in sextuplicate and repeated at least twice. Data are expressed as mean ± SD and significances are determined using one-way ANOVA followed by Tukey’s multiple comparisons test.

### 2.2. m^6^A-Methylation Involved in Enrichment of Cancer Stem Cells and Tumorigenesis of p53 Mutant Cancer Cells

We examined whether m^6^A-methylation of p53-mutant cancer cells are involved in inducing cancer stem cells (CSCs). We assessed CSCs with imaging flow cytometry in WiDr cells exposed to IRI. IRI, a common drug used in colon cancer treatments, induced CSC population (CD44v6^+^/CD133^+^) in WiDr cells (Figure 2A-C). Suppressing METTL3 expression with siRNA-METTL2 significantly reduced CSC numbers of WiDr cells exposed to IRI, by approximately 3-fold (2.8% vs.9.4% of cancer cells, p<0.001), compared to WiDr cells treated with siRNA-SC and IRI exposure (Figure 2B, 2C). As participated, WiDr cells significantly formed larger and more tumor spheres than SW48 cells in the same conditions, either vehicle or Oxa treatments (0, 1, 2 μM). We found that NPC (100 nM) significantly decreased tumor spheres of WiDr cells treated with Oxa (1.0, 2.0 μM) by approximately 7- to 13-fold (viability of tumor spheres: 10,600 vs. 1500 RLU, 10,800 vs. 800 RLU; p<0.001), as compared with these tumor spheres treated with Oxa alone (Figure 2D, 2E). NPC treatments also significantly decreased tumor spheres of MDA-MB-468 cells, compared with these spheres treated with Dox alone (0.75, 1 μM) by approximately 3- to 5-fold (viability of tumor spheres: 3,400 vs. 1,000 RLU, 3,100 vs. 550 RLU; p<0.001) (Figure S2A, S2B).

**Figure 2.**
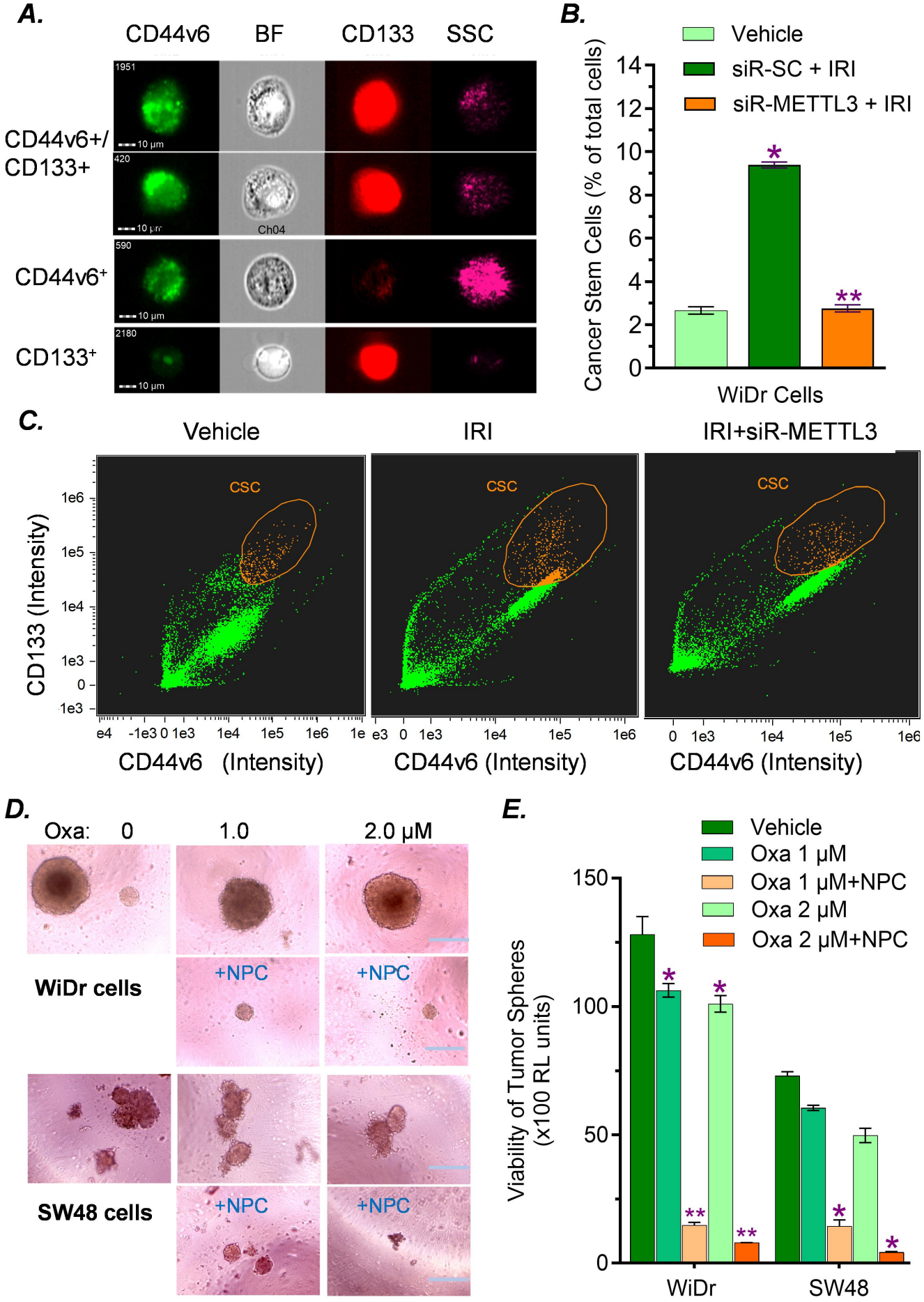
m^6^A Methylation is Involved in Inducing Cancer Stem Cells and Tumor Sphere Formation. Cells were transfected with siRNA-METTL3 (100 nM) and cultured in 5% FBS EMEM medium containing 6 μM IRI for 6 days. (A) Imaging flow cytometry analysis for colon CSCs (CD44v6+/CD133+). (B) siRNA-METTL3 decreased CSC population. *, p<0.001 compared to WiDr cells treated with vehicle; **, p<0.001 compared to WiDr cells treated with IRI and siRNA-SC. (C) Representative CSC plots of WiDr cells with various treatments. (D) Tumor spheres. Cells (250 cell/well) of colon cancer were cultured in 10% FBS EMEM medium containing Oxa alone or combined with NPC (100 nM) for 6 days. Images were captured with 100x magnification. Scale bar represents 100 μm. (E) NPC treatments decreased WiDr tumor spheres. *, p<0.001 compared with SW48 cells treated with Oxa (1 or 2 μM) alone. **, p<0.001 compared with WiDr cells treated with Oxa (1 or 2 μM) alone. All these experiments were performed in triplicate and repeated at least twice. Data are expressed as mean ± SD and significances are determined using one-way ANOVA followed by Tukey’s multiple comparisons test.

We examined the effects of inhibiting RNA methylation with NPC on tumor progression in mice. NPC remarkedly reduced WiDr tumor growth after 14 days of treatments (Figure 3A). On day 38, the tumor volumes of mice treated with NPC combined with Oxa significantly decreased by approximately 2-fold (805 vs. 1,763 mm^3^; 805 vs. 1,558 mm^3^; *p*<0.01), compared with these treated with saline and Oxa alone (Figure 3A). The tumor weights dissected after 40 days further indicated NPC significantly decreased WiDr tumors of mice treated with combination, compared to these treated with Oxa alone (Figure 3B). Further study including NPC only treatments may help validate the specific effect of NPC on sensitizing chemotherapy. The combination of Oxa and NPC did not have significant effects on the body weights or other tissues (kidney, bone marrow), compared with Oxa treatment alone (Figure S3). Immunofluorescence staining showed that colon CSCs (markers CD44v6^+^/CD133^+^) of WiDr tumors treated with Oxa plus NPC significantly decreased by approximately 2-fold (16.9 vs. 7.1% of total tumor cells, *p*<0.001) compared with WiDr tumors treated with Oxa (Figure 3D). These results indicate that m^6^A methylation under cell stress with anticancer drug involved in enriching CSCs and tumor formation of p53-mutant cancer cells. Inhibition of m^6^A methylation can eliminate enriched CSCs in p53-mutant cancer cells and tumor progression.

**Figure 3.**
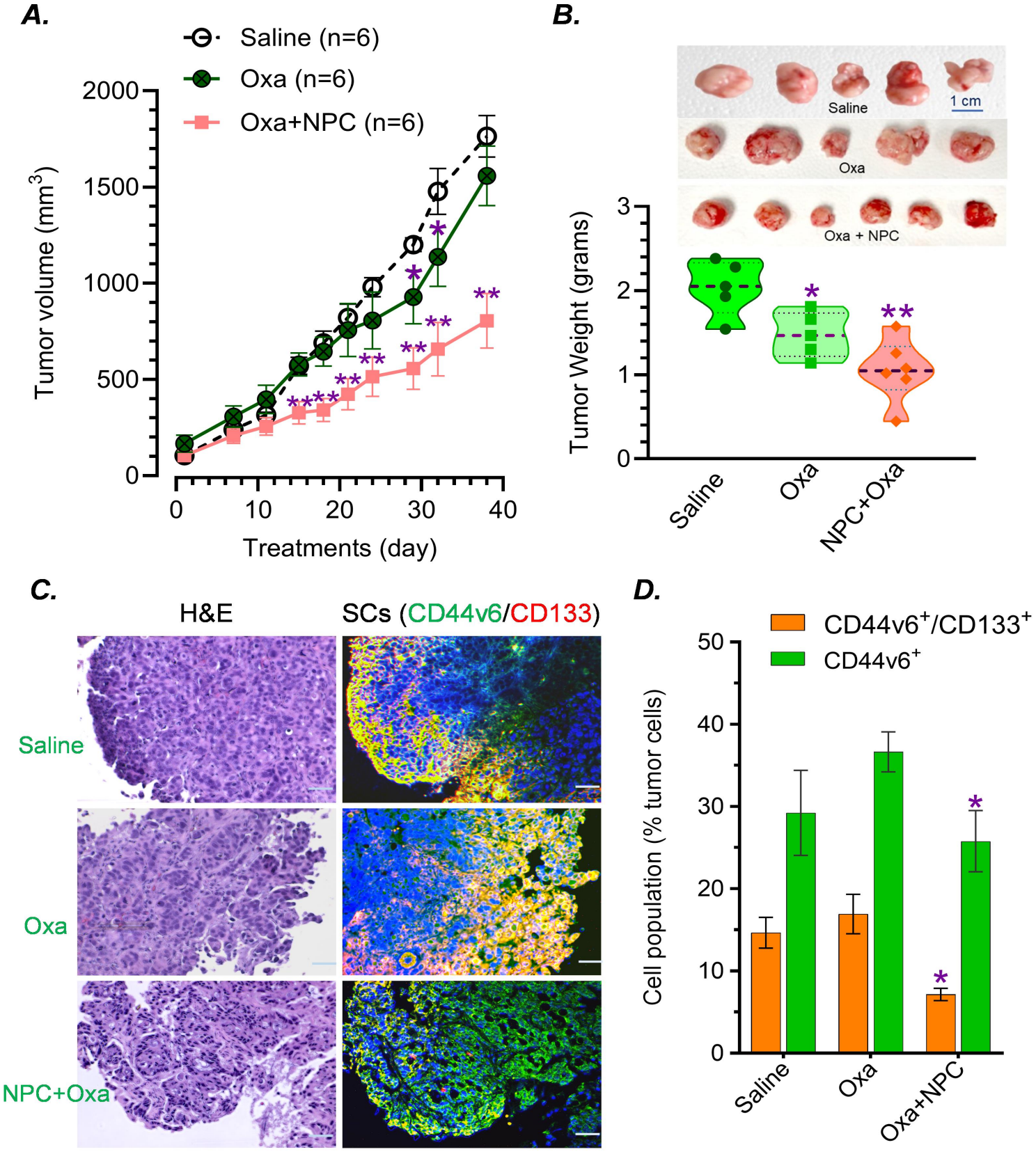
Neplanocin A Treatments Augment Oxaliplatin Effects on Tumor Growth of WiDr Cells. Mice bearing tumors generated from WiDr cells were treated with saline, oxaliplatin (Oxa 2 mg/kg, *i.p*, once every 6 days) and NPC combination (Oxa 2 mg/kg, *i.p*, once every 6 days and NPC 1 mg/kg, *i.p*, once every 3 days; 6 mice per group) for 38 days. Two mice (one male in saline, on day 28; one male in Oxa, on day 30; tumor sizes ∼20 mm) were sacrificed following animal use protocol. (A) Tumor growth in mice with treatments. The tumors of mice sacrificed early were included in statistical analyses. *, *p*<0.01 compared with WiDr tumors treated with saline or Oxa alone. (B) Tumor weights in Day 40. *, *p*<0.01 compared with WiDr tumors treated with saline; **, *p*<0.01 compared with WiDr tumors treated with Oxa alone. (C) H&E and immunofluorescence of tumors. Tumor sections were stained with H&E or fluorescent antibodies for colon CSC markers (CD44v6^+^/CD133^+^). Green, Alex Fluor 448-CD44v6; red, APC-CD133; blue, DAPI nuclear counterstain. Images were magnified 200x, and scale bar represents 50 μm. Immunohistochemistry assays were performed in three tumors and repeated twice. (D) NPC treatments eliminated colon CSCs. *, *p*<0.001 compared with WiDr tumors treated with saline or Oxa. Data are expressed as mean ± SE (Figure 3A, 3B) or means ± SD (Figure 3D) and significances are determined using one-way ANOVA followed by Tukey’s multiple comparisons test.

### 2.3. m^6^A-RNA Modification Modulated the Expression of p53 and Its Responsive Genes in Mutant Cancer Cells and Tumors

For comprehension of RNA m^6^A methylation to p53-mutants that display GOF, we assessed the protein expression of p53-mutant cells with modulated RNA methylation. Anticancer drugs, including Oxa, IRI and Dox can increase m^6^A-RNA methylation in cancer cells and tumors [16, 42, 43]. WiDr cells expressed significantly lower levels of phosphorylated p53 (pp53, Ser15) and p21 and Bax under exposure to Oxa, compared with SW48 cells under the same condition (Figure 4A, 4B). Interestingly, NPC treatments that inhibits RNA methylation substantially increased the levels of pp53, by approximately 4-fold (0.28 vs. 1.02, *p*<0.001) in WiDr cells treated with Oxa, compared with these treated with Oxa (Figure 4A, 4B). Consistently, the protein levels of p53-responsive genes, such as p21 and Bax that can induce cell proliferation arrest and apoptosis, are also significantly increased by approximately 2-fold (0.36 vs. 0.73, 0.32 vs. 0.67; p<0.001) in WiDr cells treated with NPC (Figure 4A, 4B). The NPC effects on increase of pp53 and p53-responsive gene expression also found in breast cancer MDA-MB-468 cells that harboring p53 R273H mutation (Figure S4A, S4B).

**Figure 4.**
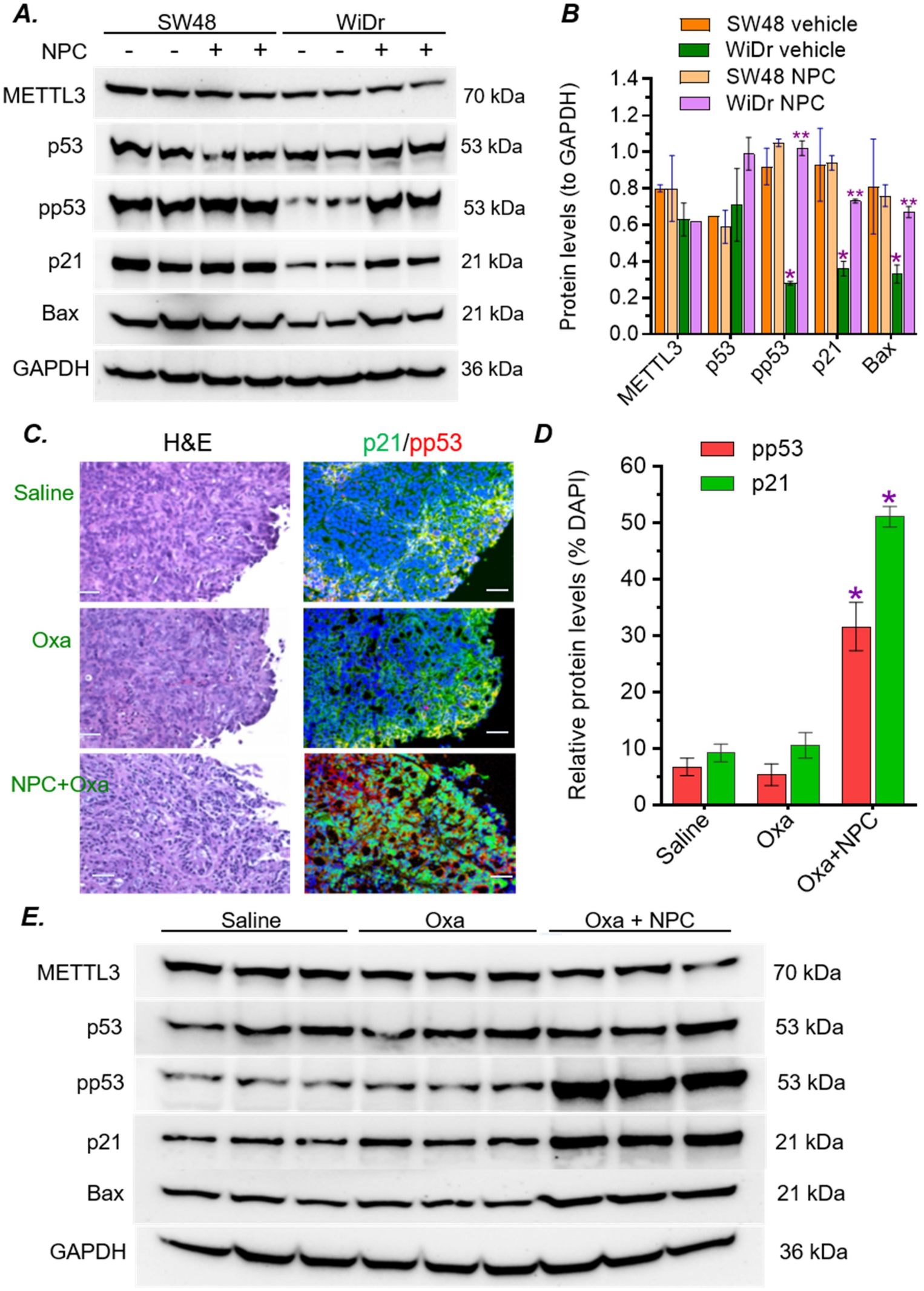
Inhibition of RNA m^6^A Methylation Modulates the Expression of p53-Responsive Proteins in p53 Mutant Cancer Cells and Tumors. (A) Western blotting for protein expression. Cells were pretreated with NPC (100 nM) vehicle for 48 h, and then exposed to 2 μM Oxa for an additional 48 h. Equal amounts of soluble proteins (50 μg/lane) were resolved 4-12% SDS-PAGE and immunoblotted with primary antibodies and HP-conjugated protein C. (B) NPC increased the expression of p53-responsive proteins in WiDr cells. *, p<0.001 compared to SW48 cells treated with Oxa alone; **, p<0.001 compared to WiDr cells treated with Oxa alone. (C) Tumor immunofluorescence for p21 and pp53. Tumor sections were stained with H&E or fluorescent antibodies. Green, Alexa Fluor 488−p21; red, Alexa Fluor 555−pp53; blue, DAPI nuclear counterstain. Representative images were magnified 200x, scale bar represents to 50 μm. (D) The relative levels of p21 and pp53. *, p<0.001, compared with WiDr tumors treated with Oxa. (E) Western blotting of tumors. Mice bearing tumors generated from WiDr cells were treated with saline, Oxa (2 mg/kg, i.p, once every 6 days) and combined with NPC (Oxa 2 mg/kg, i.p, once every 6 days and NPC 1 mg/kg, i.p, once every 3 days) for 38 days. Equal amounts of soluble proteins (50 μg/lane) extracted from tumors were applied to Wester blotting. All these experiments were performed in triplicate and repeated at least twice. Data are expressed as mean ± SD and significances are determined using one-way ANOVA followed by Tukey’s multiple comparisons test.

In immunostaining of tumor tissues, we also see pp53 and p21 protein levels are augmented, by approximately 6-fold (5.4 vs. 31.6, *p*<0.001) and 5-fold (10.5 vs. 51, p<0.001) in tumors treated with Oxa plus NPC, compared to these of WiDr tumors treated with Oxa alone (Figure 4C, 4D). Western blotting of tumor proteins showed that NPC reactivated pp53 and p53-responsive genes to suppress tumor. The pp53 levels increased by approximately 3-fold (0.3 vs. 0.9, *p*<0.001) in WiDr tumor treated with NPC combined with Oxa, compared with WiDr treated with Oxa alone (Figure 4E, Figure S4C).

### 2.4. RNA Methylation at the Mutant Codon (-Cm^6^AU-) of p53 R273H is Interacted with m^6^A Reader YTHDF2

Methyltransferase-like 3 (METTL3), which is reported responsible for majority of RNA m^6^A methylation [44], expressed in the same manner among these cancer cell lines, either p53 mutant WiDr and MDA-MB-468 or wtp53 SW48 and MCF-7 (Figure 4 and Figure S4). Analysis of RNA m^6^A with ELISA indicates both WiDr and MDA-MB-468 cells, within mutant p53 RNA molecules harboring R273H codon (-CAU-), have higher levels of m^6^A, approximately 2-fold (0.018 vs. 0.035%, 0.044 vs. 0.092%; p<0.001) than SW48 and MCF-7 cells, respectively (Figure 5A). Further, methylated RNA immunoprecipitation following by quantitative PCR (MeRIP-qPCR) showed the levels of m^6^A at the p53 codon 273 (PCR product p53-c273), are substantial higher in WiDr (p53 R273H) cells, by approximately 18-fold (20 vs. 360 pg/μg, *p*<0.001) than SW48 cells (Figure 5B, 5C). NPC treatments decreased the levels of m^6^A at the p53 codon 273 in WiDr cells by approximately 3-fold (131 vs. 360 pg/μg) (Figure 5B, 5C).

**Figure 5.**
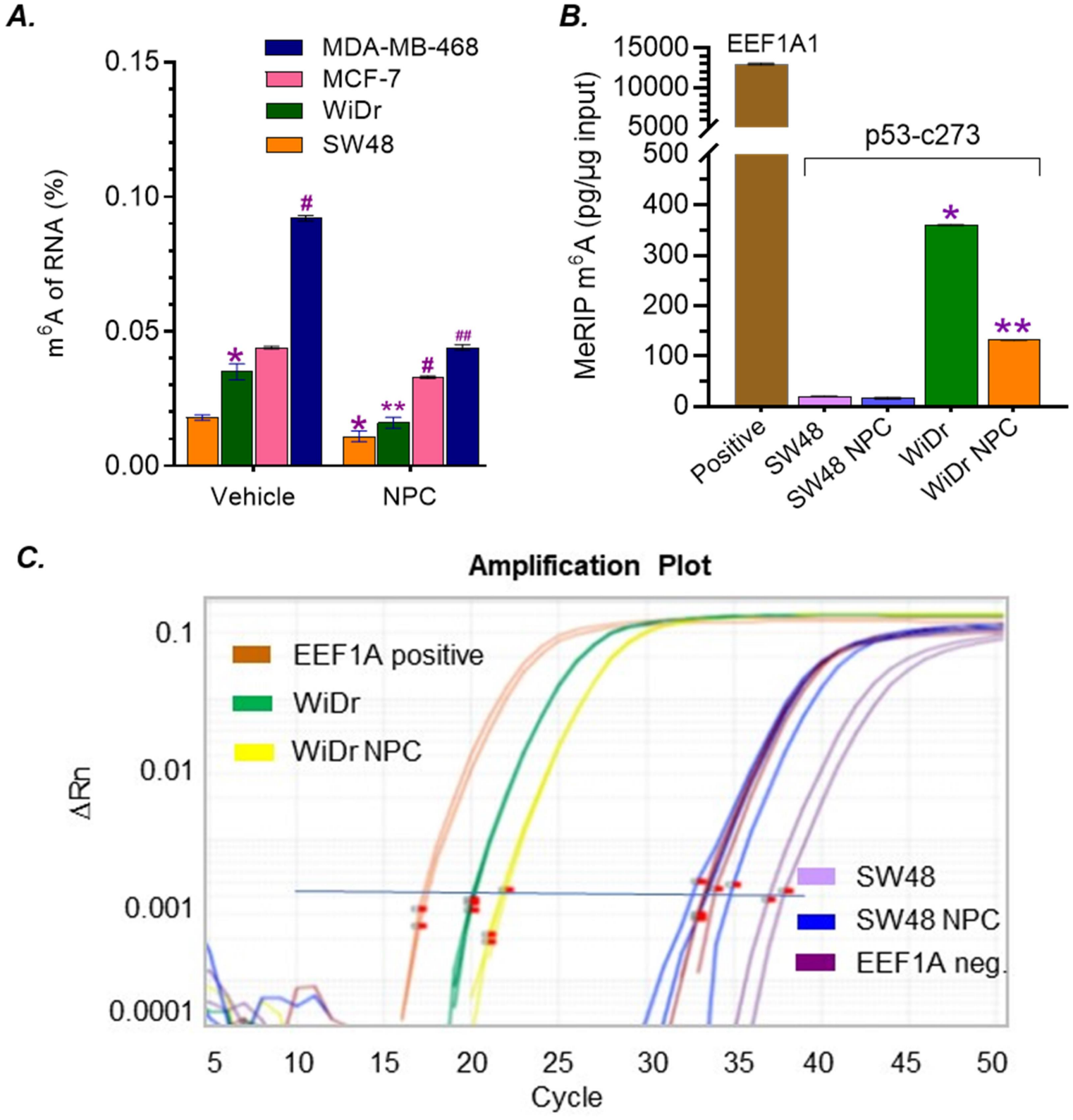
Neplanocin A Suppresses RNA m^6^A Methylation at the Mutant Codon of p53 R273H Transcripts. Cancer cells were pretreated with 100 nM NPC or vehicle for 48 h and then continually cultured in medium containing Oxa (2μM) alone or combined with NPC (WiDr, SW48), and Dox (0.5 μM) alone or combined with NPC (MDA-MB-468, MCF-7) for additional 48 h. (A) RNA-m^6^A of cancer cells. Equal amount of extracted total RNA (200 ng/reaction) was applied to ELISA for m^6^A-RNA using EpiQuick m^6^A-RNA methylation quantification kit. *, p<0.001 compared with SW48 cells pretreated with vehicle. **, p<0.001 compared with WiDr cell pretreated with vehicle. #, p<0.001 compared with MCF-7 cells pretreated with vehicle; ##, p<0.001 compared with MDA-MB-468 cells pretreated with vehicle. (B) RNA m^6^A methylation at p53 273 codon of cancer cells. After treatments, equal amount of total RNA extracted from WiDr and SW48 cells were assessed with MeRIP RT-qPCR. EEF1A1 methylated and unmethylated were used and positive and negative controls, respectively. *, p< 0.001 compared with SW48 cells; **p< 0.001 compared with WiDr cells pretreated with vehicle. (C) RT-qPCR chat. Data are expressed as mean ± SD and significances are determined using one-way ANOVA followed by Tukey’s multiple comparisons test.

The m^6^A-RNA molecules in nuclei bind to m^6^A readers, a group of RNA binding proteins and by which RNA m^6^A methylation dictates the fate of RNA transcripts via RNA stability, decay, splicing and nuclear export. For identifying the particular RBPs interacted with m^6^A-R273H and modulate the fate of p53 transcripts, we pulled down RBPs of MDA-MB-468 cells with RNA probes that include particular motifs (-CAU-, -Cm^6^AU, -CGU-). Silver staining showed that these RNA motifs were capable of capturing RBPs from MDA-MB-468 cells, and the amounts of these RBPs were decreased in cells treated with NPC, as compared with the inputs (Figure 6A). Among approximately 300 RBPs analyzed by proteomics from MDA-MB-468 cells, 56 RBPs are highly associated with the motifs of p53 R273H (Figure 6B). For instance, YTHDF2 interacted with Cm^6^AU motif is approximately 4-fold (42 vs. 167, *p*<0.001) higher than that with CAU or CGU, while CCAR2 interacted CGU or CAU is approximately 10-fold (18 vs. 160, *p*<0.001) higher than these with Cm^6^AU motif (Figure 6B). Eukaryotic translation initiation 3 subunit M (eIF3M) and DEAD-box helicase 42 (DDX42) are highly correlated with YTHDF2 bound to methylated p53 R273H (Figure 6B). Western blotting of RBPs further confirmed that it is YTHDF2 strongly interacted with p53 Cm^6^AU, rather other four RBPs, including hnRNPG, IGFBP1, SRSF10, and YTHDC1 (Figure 6C).

**Figure 6.**
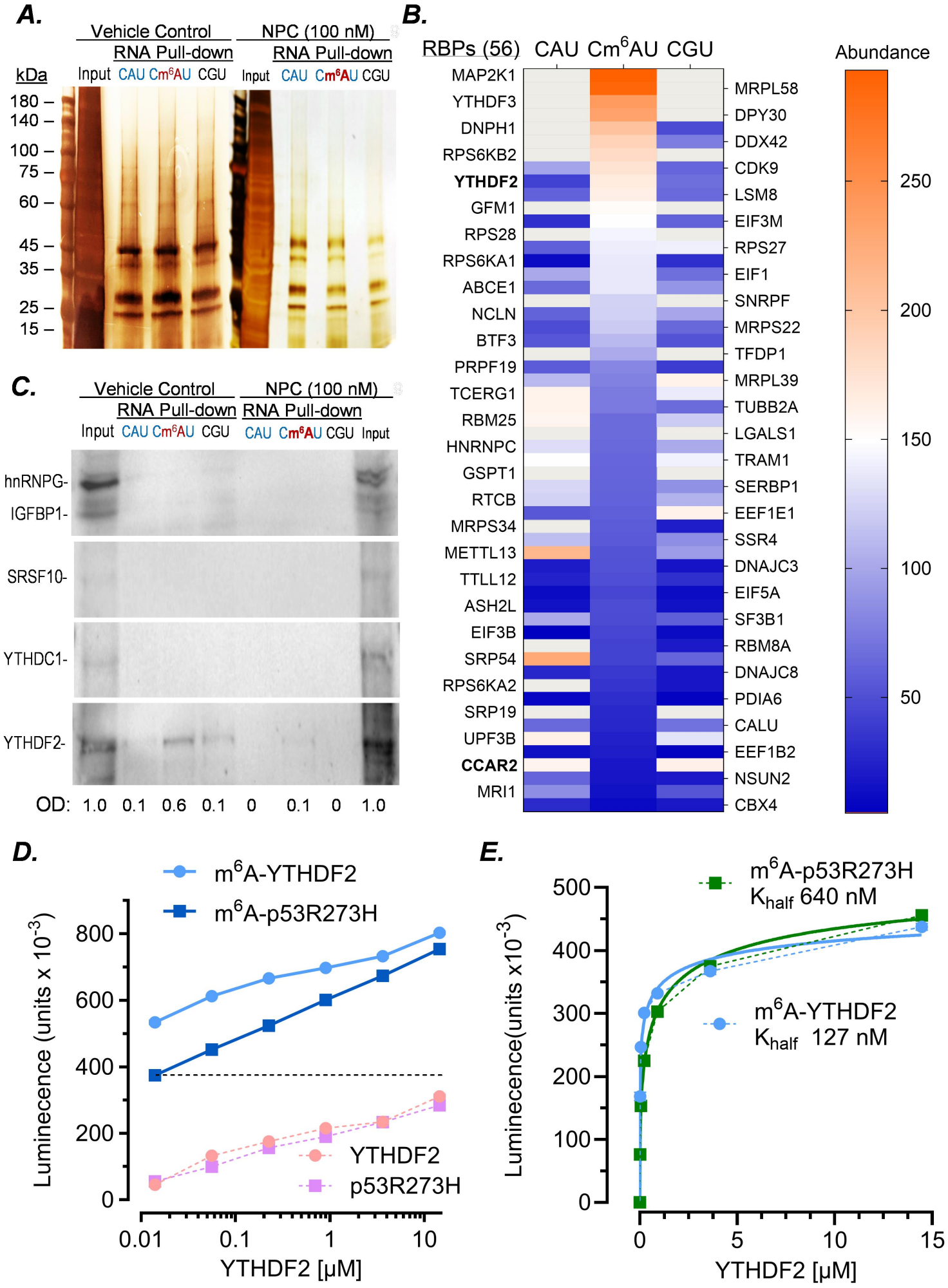
Identification of RNA Binding Proteins Interacted with RNA-m^6^A at Mutant Codon of p53R273H. Cells of MDA-MB-468 were exposure to Dox (0.5 μM, 48 h) alone or combined with NPC (100 nM, 48 h). Lysed proteins (100 μg/reaction) were incubated with RNA-probes (27-mer, -CAU-, -Cm6AU-, -CGU-; 50 pmol/per reaction) to pull down RNA-binding proteins (RBPs) by using Smart-RNA-Pull^TM^ RNA pull-down kit. (A) Silver stained RBPs. Equal volumes of eluates (10 μl equal to 28 μg of input) were resolved in 4-12% SDS-PAGE. (B) Heatmap of RBPs interacted with p53 R273H codon. Top 56 RBPs are highly associated with p53 m^6^A-R273H, based on proteomic analysis. (C) Western blot of RBPs. Equal volumes of pull-down elute (9 μl, equal to 25 μg input) were resolved and immunoblotted with corresponding antibodies. (D) Interaction of RNA p53-R273H motif (-Cm^6^AU-) with YTHDF2 protein. mR273H, RNA motif of p53 m^6^A-R273H; mYTHDF2, RNA motif of m^6^A-YTHDF2. (E) The m^6^A-RNA and RBP interaction: m^6^A-p53R273H with YTHDF2 versus m^6^A-YTHDF2 with YTHDF2. Data are expressed as mean ± SD and significances are determined using one-way ANOVA followed by Tukey’s multiple comparisons test.

We confirmed YTHDF2 is a selective m^6^A reader for p53 m^6^A-R273H by using a quantitative ELISA for RNA-protein interaction, in which each RBP was captured with a corresponding antibody and the bound RNA probe was recognized by biotin-streptavidin. Measurement of chemiluminescence produced by conjugated HRP allow us quantitatively assess YTHDF2 or other RBPs interacted with RNA motif. We found that m^6^A-R273H motif specifically bound to YTHDF2 protein, as it can bind to YTHDF2 at 14 nM, which is 1036-time less than R273H binding to YTHDF2 (14,500 nM), and presents dose-response manner (10 to 15,000 nM) (Figure 6D), like m^6^A-YTHDF2 motif reported previously [45, 46]. The interaction of m^6^A-R273 motif with YTHDF2 protein or m^6^A-YTHDF2 with YTHDF2 fits in Michaelis-Menten equation. K_half_ value for m^6^A-R273H is 640 nM, and the K_half_ for m^6^A-YTHDF2 motif is 127 nM in the same experimental condition (Figure 6E), although the K_d_ of m^6^A-RNA of YTHDF was 2.54 μM based on fluorescence polarization assay [45].

### 2.5. YTHDF2 with CCAR2 is Correlated to the Expression of R273H Mutant and Replay Effects on Drug Resistance

With the quantitative ELISA, we assessed YTHDF2, CCAR2 and other RBPs including YTHDC1, YTHDF3, SRSF3, SRSF10, SNRPF, hnRNPC and hnRNPG in cancer cells silencing of METTL3 (Figure S5, S6). The levels of YTHDF2 with m^6^A-R273H in p53 mutant MDA-MB-468 and WiDr are approximately 10-fold higher than these in MCF-7 and SW48 cells; NPC treatments remarkedly decreased the levels of YTHDF2 with m^6^A-R273H in MDA-MB-468 and WiDr cells (Figure 7A). After adjustment of YTHDF2 protein levels in these conditions (Figure 7A, 7D, 7F), the levels of YTHDF2 with m^6^A-R273H are higher in MDA-MB-468 and WiDr cells, approximately 4-fold (3.6 vs. 14, *p*<0.001) and 2-fold (3.8 vs. 8.9, *p*<0.001) than the wild-type counterparts, respectively. NPC treatments significantly decreased the levels of YTHDF2 with m^6^A-R273H, by approximately 6-fold (2.3 vs. 14, *p*<0.001) in MDA-MB-468 and 2-fold (4.6 vs. 8.9, *p*<0.001) in WiDr cells. The levels of CCAR2 with wt p53 (CGU motif) are significantly higher in MCF-7 and SW-48 cells, by approximately 2-fold than these in MDA-MB-468 and WiDr cells, respectively (Figure 7B). Western blotting assessed that the protein levels of YTHDF2 and YTHDF3 in WiDr cells are approximately 3-fold higher than these in SW48 cells. NPC treatments significantly decreased the levels of YTHDF2 and YTHDF3 in WiDr cells by approximately 3-fold, respectively. However, the CCAR2 protein levels are lowly expressed in WiDr cells and NPC treatments increased these by approximately 10-fold (Figure 7C, 7D). Similarly, the protein levels of YTHDF2 and YTHDF3 in MDA-MB-468 cells are approximately 3-fold higher than these in MCF-7 cells. NPC treatments significantly decreased the levels of YTHDF2 and YTHDF3 in MDA-MB-468 cells by approximately 2-fold, respectively. The CCAR2 protein levels are lowly expressed in MDA-MB-468 cells and NPC treatments increased that by approximately 4-fold (Figure 7E, 7F).

**Figure 7.**
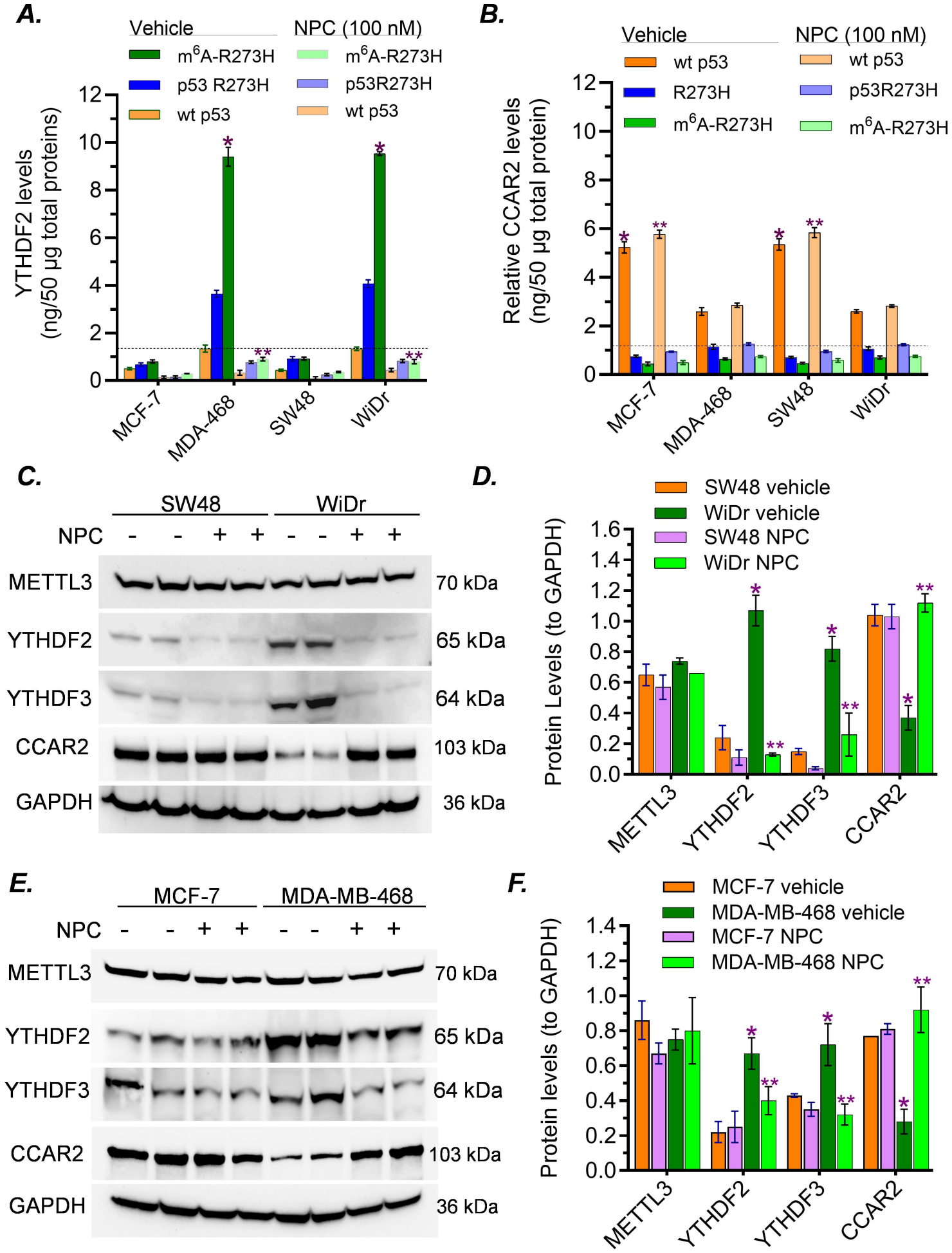
YTHDF-2 is Correlated with the Expression of p53 R273H Proteins in Cancer Cells. (A) YTHDF2 levels of cancer cells. Cancer cells were pretreated with 100 nM NPC or vehicle for 48 h and then continually cultured in medium containing Oxa (2μM) alone or combined with NPC (WiDr, SW48), and Dox (0.5 μM) alone or combined with NPC (MDA-MB-468, MCF-7) for additional 48 h. Equal amount of soluble proteins (50 μg/reaction) were incubated with bound YTHDF2 antibody for ELISA as described. *, p<0.001 compared to wt p53 cells (MCF or SW48) pretreated with vehicle; **, p<0.001 compared to MDA-MB-468 (MDA-468) or WiDr cells pretreated with vehicle. (B) CCAR2 levels in cancer cells. Equal amount of soluble proteins (50 μg/reaction) from cells were incubated with bound CCAR2 antibody for ELISA as described. *, p<0.001 compared to wt p53 cells (MCF or SW48) pretreated with vehicle; **, p<0.001 compared to MDA-MB-468 (MDA-468) or WiDr cells pretreated with vehicle. (C) & (D) Western blot of colon cancer cells. Equal amount of soluble proteins (50 μg/lane) were applied to immunoblotting, as described before. (E) & (F), NPC modulates RBP expression in MDA-MB and WiDr cells. *, p<0.001 compared to wt p53 cells (MCF or SW48) pretreated with vehicle; **, p<0.001 compared to MDA-MB-468 (MDA-468) or WiDr cells pretreated with vehicle. Data are expressed as mean ± SD and significances are determined using one-way ANOVA followed by Tukey’s multiple comparisons test.

Consistent with m^6^A methylation in p53 mutant cells, NPC treatments significantly decreased the levels of m^6^A-RNA in WiDr tumors, compared with these treated with saline or Oxa (Figure 8A). Immunostaining of YTHDF2 with p21 or CCAR2 with p21 indicated that NPC treatments significantly decreased the levels of tumor YTHDF2 by approximately 3-fold (7.8 vs. 24 % of DAPI; *p*<0.001) while enhanced CCAR2 by 2-fold (19 vs. 39 % DAPI), compared with treatments of Oxa alone (Figure 8B-D), respectively. Western blotting showed that NPC treatments reduced the levels of YTHDF2 by approximately 2-fold (0.7 vs. 1.7, p<0.001) and augmented CCAR2 by approximately 2-fold (0.78 vs. 1.4, p<0.001), compared with tumors with treatments of Oxa alone (Figure 8E, 8F). Altogether, these results demonstrated that YTHDF2 is interacted with m^6^A-R273H while CCAR2 is interreacted with wtp53 to mediate p53 transcripts for p53 R273H mutant expression.

**Figure 8.**
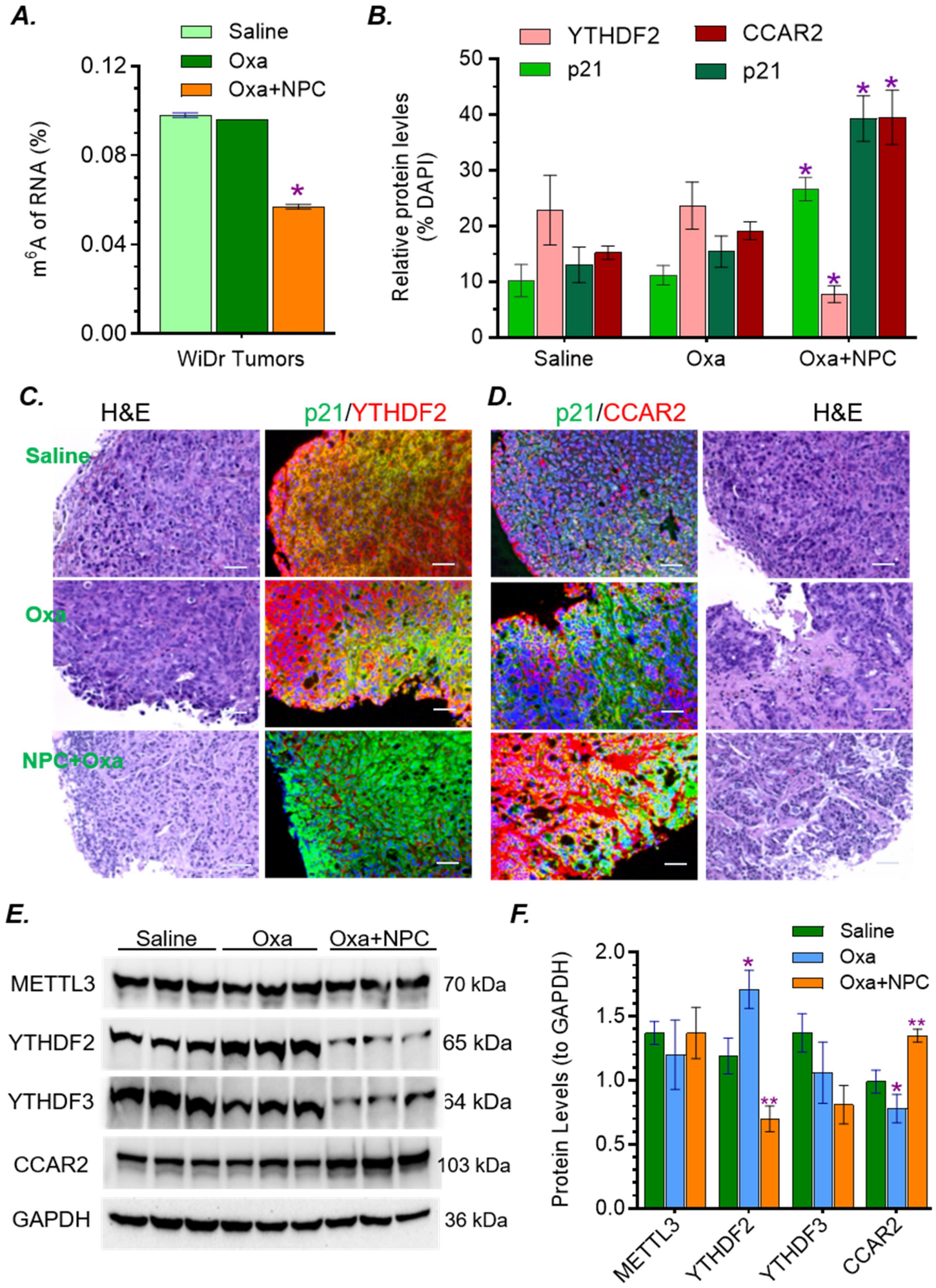
YTHDF and CCAR2 are Correlated to the Expression of p53 Mutant in WiDr Tumors. Mice bearing WiDr tumors were treated with vehicle, oxaliplatin (Oxa 2 mg/kg, i.p, once every 6 days) alone and combined with NPC (NPC 1 mg/kg, *i.p*, once every 3 days) for 38 days. (A) m^6^A-RNA of Tumors. Equal amounts of total RNA (200 ng/reaction) extracted from tumor samples were applied to ELISA for m^6^A-RNA. *, p<0.001 compared with tumors treated with Oxa (2 mg/kg) or saline. (B)-(D) Immunostaining of YTHDF2 and CCAR2 in tumors. Tumor sections were stained with H&E or fluorescent antibodies. Green, Alexa Fluor 488−p21; red, Alexa Fluor 555−YTHDF2 (Figure 8C); Alex Fluor 555-CCAR2 (Figure 8D); blue, DAPI nuclear counterstain. Representative images were magnified 200x, scale bar represents to 50 μm. *, p<0.001 compared with tumors treated with Oxa (2 mg/kg) or saline. (E) & (F) Wester blotting of tumor RBPs. Equal amounts of soluble proteins (50 μg/lane) extracted from tumors were applied to immunoblotting. *, *p*<0.001 compared with tumors treated with saline. **, *p*<0.001 compared with tumors treated with Oxa. All these experiments were performed in triplicate and repeated at least twice. Data are expressed as mean ± SD and significances are determined using one-way ANOVA followed by Tukey’s multiple comparisons test.

To examine the effects of YTHDF2 and CCAR2/DBC1 on the GOF of p53 R273H mutant in cancer cells, we used DF-A7, a selective small-molecule degrader and inhibitor of the YTHDF2 protein [47] and siRNA-CCAR2 [48]. We found that that DF-A7 treatments significantly sensitized WiDr cells to IRI and decreased the IC_50_ values, by approximately 9-fold (1.4 vs. 12.2 μM, *p*<0.001), compared with WiDr cells with vehicle, although DF-A7 did not have any effect on SW48 cell response to IRI (Figure 9A, 9E). Similarly, DF-A7 treatments remarkedly reduced the IC_50_ values for Dox in breast cancer MDA-MB-468 cells, by approximately 20-fold (0.1 vs. 2.01, *p*<0.001) (Figure 9B, 9F). Silencing CCAR2 with siRNA-CCAR2 decreased cell responsiveness of SW48 and MCF-7 to anticancer drugs (Figure 9C-F). siRNA-CCAR2 treatments augmented the IC_50_ values for IRI in SW48 cells, by approximately 2-fold (1.4 vs. 3.1, *p*<0.001) compared with siRNA-SC (Figure 9C, 9E). siRNA-CCAR2 increased the IC_50_ values for Dox in MCF-7 cells, by approximately 2-fold (1.48 vs. 3.0, *p*<0.001). These results suggest that YTHDF2 interacted with p53 R273H (Cm^6^AN), in contract to CCAR2 with wtpp53 (CGA), in involved in promoting GOF of p53 mutants in cancer cells.

**Figure 9.**
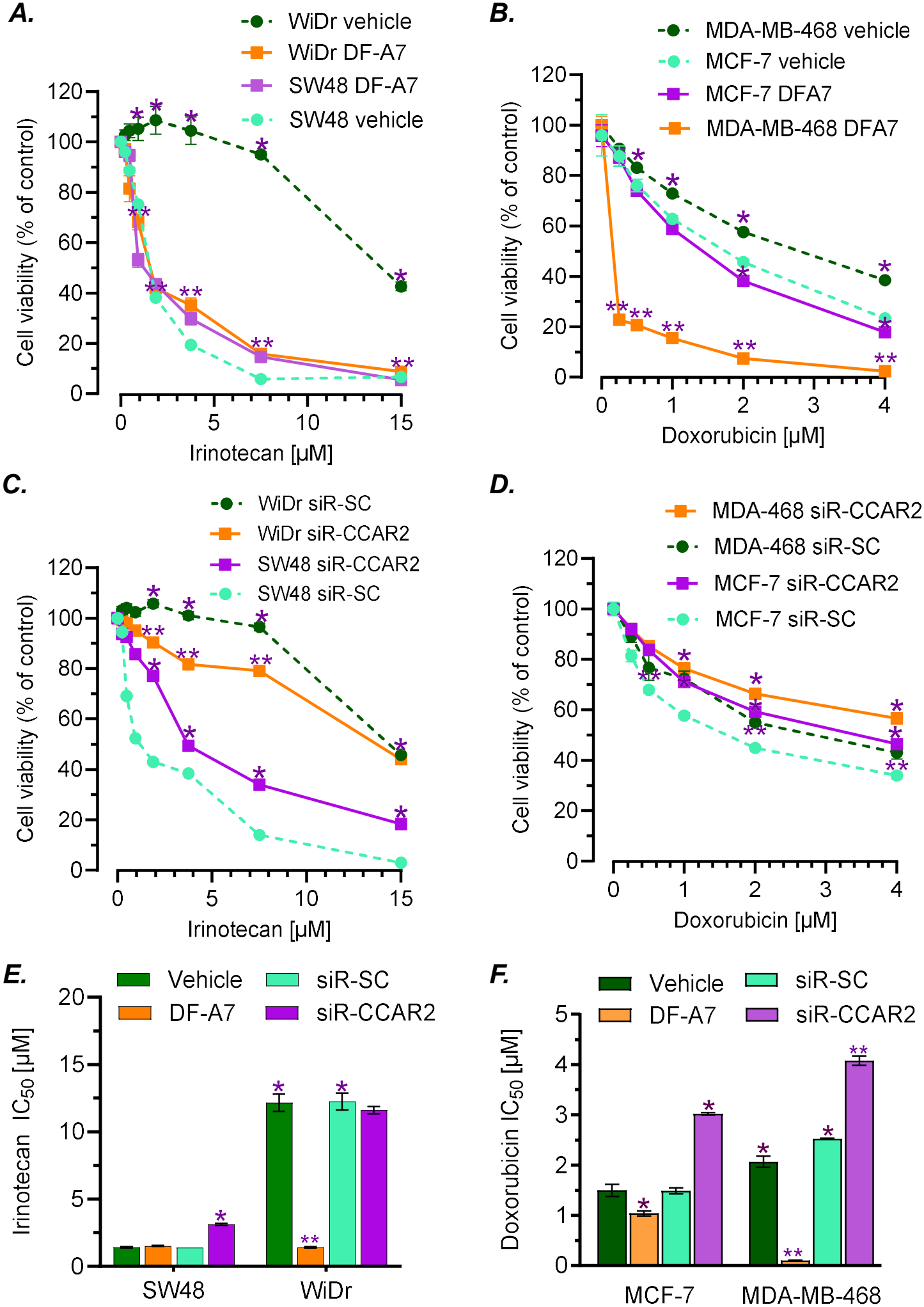
Effects of YTHDF2 and CCAR2 on Cancer Drug Resistance. After pretreatments of DFA7 (100 nM, 48 h) or transfected with siRNA-CCAR2 (siR-CCAR2, 100 nM), cells were continuously co-treated with Dox or IRI for additional 72 h. (A) Colon cancer cell response to IRI. *, p<0.001 compared to SW48 pretreated with vehicle; **, p<0.001 compared with WiDr pretreated with vehicle. (B) Breast cancer cell response to Dox. *, p<0.001 compared to MCF-7 cells pretreated with vehicle; **, p<0.001 compared with MDA-MB-468 (MDA-468) cells pretreated with vehicle. IC_50_ for Dox of cancer cells. (C) CCAR2 silenced colon cancer cell response to IRI. *, p<0.001 compared to SW48 with siR-SC; **, p<0.001 compared to WiDr with siR-SC. (D) CCAR2 silenced breast cancer cell response to Dox. *, p<0.001 compared to MCF-7 cells with siR-SC; **, p<0.001 compared to MDA-468 with siR-SC. (E) IC_50_ values for IRI. *, p<0.001 compared to SW-48 cells with vehicle or siRNA-SC; **, p<0.001 compared with WiDr cells with vehicle. (F) IC_50_ values for Dox. *, p<0.001 compared to MCF-7 cells with vehicle or siR-SC; **, p<0.001 compared with MDA-MB-468 cells with vehicle or siR-SC. All experiments for cell viability were performed in sextuplicate and repeated at least twice. Data are expressed as mean ± SD and significances are determined using one-way ANOVA followed by Tukey’s multiple comparisons test.

### 2.6. YTHDF2 with CCAR2 is Involved in Mediating Drug Resistance of TP53 R248Q Mutant

To explore the possible effect of YTHDF2 in other mutant cancer cells, we assessed RNA-m^6^A methylation in breast cancer HCC70 cells that carry TP53 R248Q (-CAG-). The m^6^A-RNA of HCC70 cells were higher than MCF-7 cells, by approximately 2-fold (0.04 vs. 0.09, *p*<0.001), and NPC treatments significantly decreased (Figure 10A). Among approximately 220 RBPs analyzed by proteomics from HCC70 cells, 56 RBPs are highly associated with the motifs of p53 R248Q (Figure 10B). Interestingly, it was found that YTHDF2 and YTHDF3 as well as CCAR2 are associated with R248Q, although the majority of RBPs identified with R248Q are different from these with R273H (Figure 6B). YTHDF2 and YTHDF3 were highly bound to methylated R248Q (Cm^6^AG motif) and their bindings were decreased after NPC treatments (Figure 10B). In contrast, CCAR2 was highly bound to CAG motif or Cm^6^AG with NPC treatments (Figure 10B). ELISA for RBPs showed that the YTHDF2 levels with m^6^A-R248Q in HCC70 cells are 2-fold higher than these with R248Q and NPC treatments decreased YTHDF2 with m^6^A-R248Q by approximately 8-fold (1.0 vs. 8.1 ng/50 μg, *p*<0.001) (Figure 10C). The levels of CCAR2 with wtp53 was approximately 3-fold higher than these with m^6^A-R248 or R248Q in HCC70 cells (Figure 10C). The correlation of methylation at the m^6^A-mutant with YTHDF2 was confirmed by using Western blotting (Figure 10D, Figure 7S). The expression of pp53 and p53-responsive genes (p21, Bax) are significantly lower in HCC70 cells than MCF7, but NPC treatments enhanced the levels of pp53 in HCC70 cells, by approximately 4-fold (0.3 vs. 1.2, *p*<0.001) (Figure 10D, Figure S7). NPC treatments that inhibits RNA methylation or DF-A7 that reduces YTHDF2 interaction with m^6^A-RNA and transcript stability, both decreased Dox IC_50_ values, by approximately by 2-fold in HCC70 cells (Figure 10E). these results suggest YTHDF2 is involved in enhancing mRNA-m^6^AR248Q for expression p53 mutant and result in Dox resistance.

**Figure 10.**
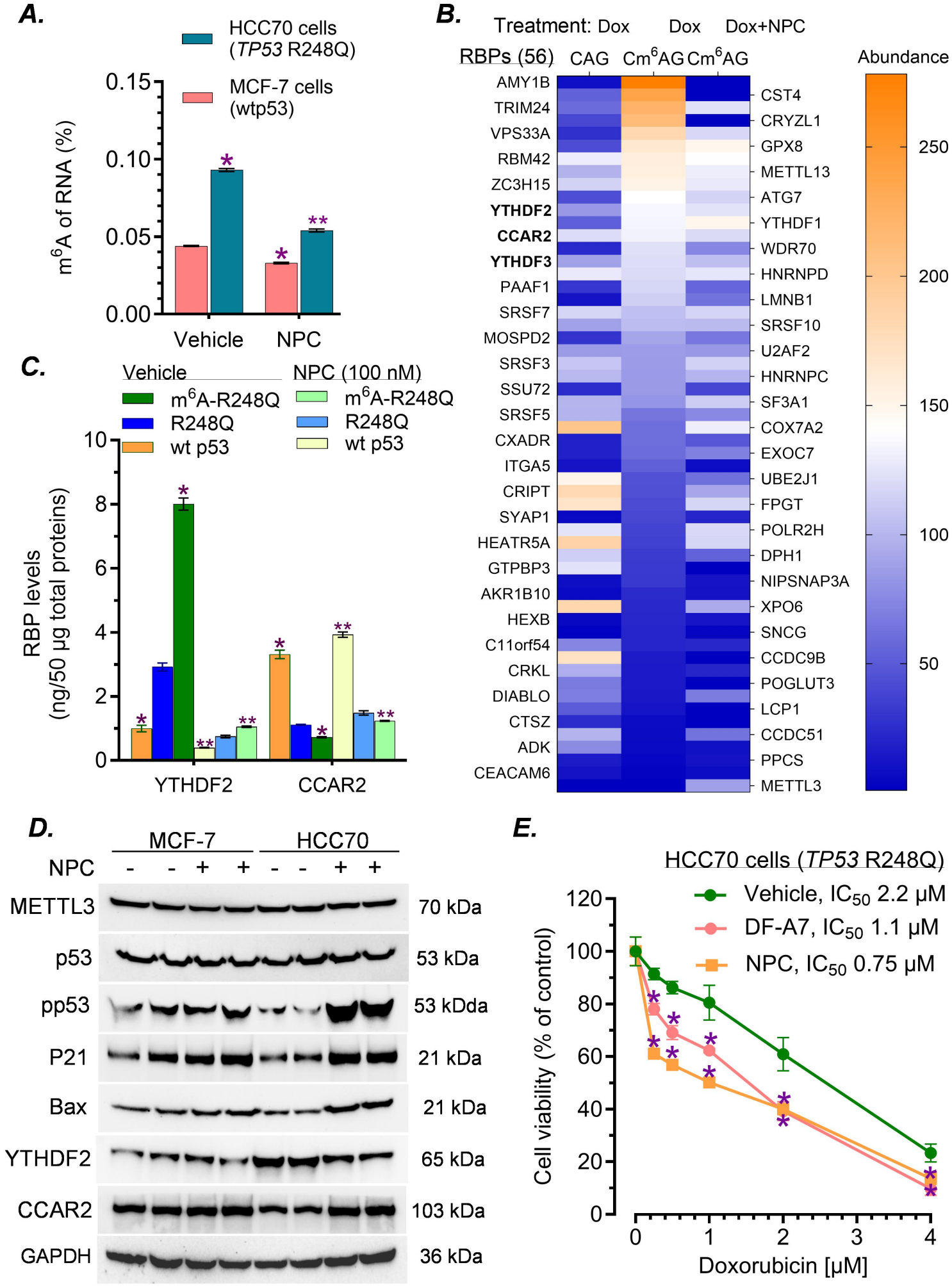
YTHDF2 is Involved in Mediating Drug Resistance of TP53 R248Q Mutant. Cells were pretreated with 100 nM NPC or vehicle for 48 h and then continually cultured in medium containing Dox (0.5 μM) for additional 48 h. (A) m^6^A-RNA of cells. *, *p*<0.001 compared with MCF-7 cells treated with vehicle; **, *p*<0.001 compared with HCC70 cells treated with vehicle. (B) Heatmap of m^6^A RBPs in HCC70 cells. (C) Levels of YTHDF2 and CCAR2 of HCC70 cells analyzed with ELISA. *, *p*<0.001 compared to RNA probe R248Q in cells treated with vehicle. **, p<0.001 compared to RNA probe R248Q in cells treated with NPC. (D) Western blotting of p53. (E) Cell response to Dox. HCC70 (TP53 R248Q, -CAG-) cells were pretreated with NPC or DF-A7 (100 nM for 48 h) and then continuously co-treated with Dox for additional 72 h. *, *p*<0.001 compared to cells treated with vehicle. Data are expressed as mean ± SD and significances are determined using one-way ANOVA followed by Tukey’s multiple comparisons test.

## 3. Discussion

RNA m^6^A methylation plays a crucial role in modulating the fate of mRNA transcripts for translation of proteins [30, 49]. Advanced to previous reports, our present study found that the RNA m^6^A methylation at the mutant codon of *TP53,* in examples of *TP53* R273H and *TP53* R248Q, mediates the expression of missense mutant proteins and the GOF effect on cancer drug resistance. Primarily, our study indicates RNA m^6^A methylation is highly responsible for the GOF of TP53 R273H in cancer drug resistance. Both cancer cell lines, WiDr and MDA-MB-468 carrying homozygous *TP53* R273H (-CAU-) [12, 50, 51] achieved GOF, including drug resistance (Figure 1) and enriched cancer stem cells for tumorigenesis (Figure 2, Figure 3), as compared with the corresponding wtp53 cell lines (SW48, MCF-7). Suppressing RNA m^6^A methylation, by either siRNA silencing of METTL3 expression or NPC to inhibit RNA methylation through disrupting methyl group transport by *S*-adenosylmethionine (SAM)/*S*-adenosylhomocysteine (SAH) recycling [40, 41], remarkedly reversed drug resistance (Figure 1D, 1F, S1), decreased CSC population and tumor sphere formation (Figure 2, Figure 3D) in WiDr and MDA-MB-468 cells. Further NPC treatments significantly increased the therapeutic effects of Oxa in mice bearing *TP53* R273H mutation (Figure 3A, 3B). Anticancer drugs (Oxa, Dox) significantly increased the levels of m^6^A-RNA in the mutant cancer cell lines (WiDr, MDA-MB-468), compared with wtp53 cells (Figure 5A). NPC significantly decreased m^6^A-RNA levels in mutp53 cells or tumors (Figure 5A, 8A). These results revealed that m^6^A methylation under the treatments of anticancer drugs are responsible for the GOF of *TP53* R273H in cancer cell lines examined. This finding is consistency with our previous reports showing RNA m^6^A methylation is highly correlated with drug-resistance of isogenous cell models transfected with *TP53* R273H mutant [9, 38], and the deactivated natural killer cells by breast cancer harboring homozygous p53 R273H mutation [36]. It is noticed that silencing of METTL or inhibition of RNA methylation sensitized MCF-7 cells to Dox (Figure 1E, 1F), suggesting this sensitive effect also includes mutp53-independent factors. Although suppressing RNA m^6^A methylation is a specific approach for improving chemotherapy of cancer cells with p53 mutations, the out-target effects of NPC should be further investigated, compared with NPC alone treatments *in vivo*.

Further, current study pinpoints m^6^A at the mutant codon of *TP53* R273H regulates the expression of mutp53 protein. m^6^A is the most common internal mRNA modification found, and is mainly catalyzed by METTL3 in mammalian cells [44, 52], including cancer cell lines examined in this study (Figure 4A, 4B, S4A, S4B). Based on MeRIP-qPCR analysis of the p53-c273 region, the transited adenosine (A from guanine G) in p53 R273H codon (-CAU-) was substantial methylated by METTL3/14 in homozygous mutp53 from WiDr cells (Figure 5B, 5C), as reported in heterozygous mutant in SW48/p53 cells [9]. It is aware that the mutant codon of *TP53* R273H is not any perfect one fitting the RRACH/DRACH ([G/A/U-[G/A]-A-C-[A/C/U]) motif reported for m^6^A writer, METTL3/14 [44, 53, 54]. It is also possible that the enhanced m^6^A levels attributed from others, rather the Cm^6^AU alone. Further studies utilize advance analyses, such as miCLIP, SELECT or direct RNA-based mapping [55], would validate this issue and identify individual m^6^A at other mutant codons. Assessments of m^6^A in cell models and tumors with ELISA and MeRIP-qPCR adduced that p53 R273H displayed markedly higher levels of m^6^A in transcripts and that were inhibited by NPC treatments (Figure 5, 8A). Interestingly, m^6^A methylation is consistently correlated with the protein expression of p53 and p53-responsive genes (p21, Bax) in cells and in tumor-bearing mice (Figure 4, S4). With m^6^A methylation under anticancer drug treatments, mutp53 cells and their tumors expressed significantly lower levels of pp53, p21 and Bax proteins, compared to wtp53 SW48 or MCF-7 cells; conversely, NPC treatments remarkedly increased the protein levels of pp53, p21 and Bax (Figure 4, S4) in mutp53 WiDr and MDA-MB-468 cells. So far, we still do not have direct evidence supporting m^6^A methylation enhance mutp53 protein levels in these cell models. Overall, these results mentioned above indicate RNA m^6^A methylation at mutant codon of *TP53* R273H is correlated to maintaining the expression of p53 mutant protein while silencing expression of functional pp53, even though the effects of YTHDF2 and CCAR2 on are unresolved.

RNA m^6^A modification that determines the fate of mRNA relies on m^6^A readers, a particular group of RNA-binding proteins (RBPs) that recognize and bind to the m^6^A motifs on transcripts and forward modulate RNA processing [56, 57]. Several reports indicate that RNA m^6^A modification is correlated with the expression of p53 mutants and neoplastic transformation [9, 16, 36, 58, 59]. Furthermore, this study evidenced that YTHDF2 that bound to methylated mutant codon (-Cm^6^AU-) over CCAR2 bound to wild-type codon (-CGU-), regulates mutp53 expression in cancer cells with RNA methylation under stress. Analyses of pull-down RBP proteomics and Western blotting distinguished YTHDF2 tightly interacted with the Cm^6^AU motif of p53 R273H, compared to CAU or CGU probe (Figure 6B, 6C). On the other hand, a novel quantitative ELISA for RBP-interacted with p53-R273H motif detected YTHDF2 specifically bound to methylated p53 R273H (Cm^6^AU), similar to YTHDF2 with the m^6^A-RNA motif for YTHDF2 reported [60] (Figure 6D, 6E). In mutp53 cells and their tumors, YTHDF2 was correlated with m^6^A methylation under anticancer treatments; however, CCAR2 was only tightly associated with wtp53 cells or mutp53 cells treated with NPC (Figure 7A-F, Figure 8A-F). YTHDF2 was initially characterized as a major m^6^A reader recognizes and binds to a conserved core motif (Gm^6^AC) for facilitating mRNA degradation [31]. It is also known now YTHDF2 to enhance protein translation by binding to m^6^A mRNAs, such as OTC4, MYC and VEGFA for cancer stem cells [32–34]. Recent study elucidated that YTHDF2 forms a tangible interaction with the eukaryotic translation initiation factor eIF3F and the RNA helicase DDX1, thereby enhancing the synthesis of proteins in tumor cells for chemotherapy resistance [32]. Although YTHDF2 negatively regulates wtp53 mRNA stability by recognizing and promoting the degradation of m^6^A-modified wtp53 mRNA [61, 62], mutp53 possesses a distinct mRNA sequence that may offer unique regulatory mechanists. RNA-binding proteomics showed eIF3M and DDX42 are highly correlated with YTHDF2 bound to methylated p53 R273H motif (Figure 6B). Applying DF-A7 to block YTHDF2 bound with m^6^A-R273H significantly decreased its GOF in drug resistance (Figure 9A-F) supports YTHDF stabilizing m^6^A-p53R273H transcripts for mutant protein expression. Cell cycle and apoptosis regulator 2 (CCAR2, also known as deleted in breast cancer 1, DBC1) is an important player of the DNA damage response. Upon genotoxic stress, CCAR2 promotes p53-dependent apoptosis by activating and stabilizing p53 via inhibition of SIRT1-mediated deacetylation and repression of wtp53 [63, 64]. More importantly, as a transcriptional coregulator, CCAR2 binds directly to RNA Polymerase II and mRNAs and helps to integrates transcription elongation with alternative mRNA splicing [65, 66]. We see silencing of CCAR2 resulted in drug resistance in SW48 and MCF-7 cancer cells carrying wtp53, rather than mutp53 cells (Figure 9A-F). These integrated results substantiated YTHDF2 is a key player in p53 R273H mutant expression upon RNA m^6^A methylation. It is noticed that the levels of p53 protein did not substantially decrease with YTHDF2 after suppressing RNA methylation (Figure 4, S4), and silencing CCAR2 also sensitized MDA-MB-468 cells to Dox (Figure 9F), thus the reciprocal binding preference (YTHDF2 to m^6^A-mutant codon; CCAR2 to unmodified mutant codon or WT codon) characterized here needs to be further investigated to see their actual roles in regulating p53 expression in cancer cells carrying p53 mutation.

In addition to p53 R273H discussed above, we also found that m^6^A methylation as well as modification transpired at p53 R248Q (-CAG-) in breast cancer HCC70 cells, as compared with MCF-7 cells (Figure 10A-E). The methylated p53 R248Q (-Cm^6^AG-) is tightly interacted with YTHDF2 (Figure 10A, 10B, 10C). NPC treatments significantly decreased RNA m^6^A methylation and increased protein levels of pp53 and p53-responsive genes (p21, Bax) of HCC70 cells (Figure 10A, 10D, Figure S7). Inhibition of YTHDF2 with DF-A7 or suppression of m^6^A methylation re-sensitized mutp53 HCC70 cells to Dox treatments (Figure 10E). Altogether, our present study demonstrated that RNA m^6^A methylation at the mutant codons of TP53 (R273H, R248Q) relays cell stress to express mutant proteins via YTHDF2 with CCAR2 and promotes oncogenic GOF in cancer drug resistance. These findings suggest targeting m^6^A methylation and m^6^A readers, in example YTHDF2/3 can effective reverse drug resistance and improve cancer treatments.

## 4. Materials and Methods

### 4.1. Cell Culture

The human WiDr (missense mutation *TP53* R273H) and SW48 (*TP53* wild-type) colorectal adenocarcinoma cell lines were purchased from American Type Culture Collection (ATCC; Manassas, VA) [38, 67, 68]. Cells were cultured in ATCC-formulated EMEM containing 10% fetal bovine serum (FBS), 100 units/mL penicillin, 100 μg/mL streptomycin and 584 mg/L l-glutamine. SW48 cells were cultured in RPMI-1640 media containing 10% fetal bovine serum (FBS), 100 units/mL penicillin, 100 μg/mL streptomycin and 584 mg/L l-glutamine. Human breast adenocarcinoma MDA-MB-468 cells (*TP53* R273H^+/+^; ER^-^) [69, 70], HCC70 (TP53 R248Q^+/+^) [71, 72] and MCF-7 (wild-type TP53) breast cancer cells, NCI-H1755 lung adenocarcinoma (TP53 R273H^+/^) and MCF-10A cells (noncancerous mammary epithelial, ER^+^, wild-type p53) were purchased from ATCC (Manassas, Virginia). MDA-MB-468 and MCF-7 cells were maintained in Dulbecco’s-modified Eagle’s medium (DMEM, Invitrogen) supplemented with 10% fetal bovine serum (FBS) and 100 units/mL penicillin, 100 μg/ml streptomycin, and 584 mg/liter l-glutamine. HCC70 and NCI-H1755 cells were maintained in RPMI-1640 medium supplemented with 10% fetal bovine serum (FBS) and 100 units/mL penicillin, 100 μg/ml streptomycin, and 584 mg/liter l-glutamine. All cell lines were authenticated at ATCC using Short Tandem Repeat (STR) profiling against the ATCC database, and routinely tested for mycoplasma in our laboratory. All cells were maintained in an incubator humidified with 95% air and 5% CO_2_ at 37°C, and the cells among passages 4-15 were placed for the following treatments, unless further description.

### 4.2. Gene Silencing of METTL3 and CCAR2

Silencing of METTL3 and CCAR2 was accomplished as described previously [9, 73]. siRNA-METTL3 or CCAR2 (siR-METTL3 or siR-CCAR2; 100 nM) and siRNA-scrambled control (siRNA-SC; 100 nM) were introduced into cells (3 × 10^6^/100-mm dish; 4000 cells/well in 96-well plates) after overnight growth, facilitating with Lipofectamine 2000 in Opti-MEM reduced-serum medium (Thermo Fisher Scientific) for 4 h. The cells continuously grew in 5% FBS medium for an additional 48 h. In combination treatment groups, cells were then treated with IRI or Dox in 5% FBS medium for an additional 72 h. siRNA-METTL3 and siRNA-scrambled were purchased from Santa Cruz Biotechnology (Dallas, TX, USA) and siRNA-CCAR2 were purchased from MedChemExpress (Monmouth Junction, NJ, USA).

### 4.3. Cell viability assay

Cell viability was assessed using the CellTiter-Glo luminescent cell viability assay kit (Promega, Madison, WI), as described previously [12, 14]. Briefly, cells (4,000 cells/well) were grown in 96-well plates overnight and then transfected with siRNA-METTL3 or siRNA-CCAR2. After 4 h siRNA transfection, cells were grown in 5% FBS medium containing drugs for an additional 72. For combination treatment, cells were cultured in 10% FBS medium containing neplanocin A (NPC) for 48 h in advance and placed into 96-well plates for overnight growth and co-cultured with drugs for an additional 72 h. Cell viability was assessed in a Synergy HT microplate reader (BioTek, Winnooski, VT, USA), following incubation with reagent of CellTiter-Glo Luminescent Cell Viability kit (Promega, Madison, WI). Irinotecan hydrochloride, doxorubicin hydrochloride and oxaliplatin were purchased from Millipore Sigma (St. Louis, MO, USA). Neplanocin A (NPC, an inhibitor of *S*-adenosylhomocysteine hydrolase) was purchased from Cayman Chemical (Cayman Chemical, Ann Arbor, MI, USA). DF-A7 (a specific degrader/inhibitor of m^6^A reader YTHDF2) was purchased from ProbeChem (Catalog#PC-22438, ProbeChem, Shanghai, China) [47].

### 4.4. Tumor-sphere formation assay

It was conducted as previously described with minor modification [16, 74]. Briefly, cells (passages 3-10; 250 cells) in 10% FBS media were placed into 96-well ultra-low binding microplates and cultured for 6 days. Images of tumor spheres were captured using an EVOS FL cell imaging system with color CCD camera (100 x magnification; Thermo Fisher Scientific). Cell viability of tumor spheres was further assessed with CellTiter-Glo reagent, as described above (Cell viability assay).

### 4.5. Imaging flow cytometry analysis

Imaging flow cytometry was carried out as described previously [12, 16, 75]. After treatments, suspended cells (10^6^ cells/ml) were incubated with human CD44v6 Alexa Fluor^®^ 488-conjugated antibody (2F10; mouse IgG1; from R&D Systems, Minneapolis, MN, USA) and human CD133 APC-conjugated antibody (170411; mouse IgG2b; from R&D Systems) in 1% BSA-containing PBS at 4°C for 45 min. After washing, cells were resuspended in 1% BSA PBS (5 x 10^5^ cells/150 μL) and analyzed using an Amnis Imagestream Mark II Imagestream software, and the data were further analyzed using the IDEAS v6.2 program.

### 4.6. ELISA of m^6^A-RNA

The amounts of m^6^A-RNA of cells with treatments were analyzed using EpiQuick m^6^A RNA methylation quantification kit (colorimetric; EpigenTek^TM^, Famingdale, NY, USA), according to the manufacturer instruction [16, 36, 76]. Briefly, total RNA was extracted from cells treated with drug alone or combined with NPC (100 nM, 48h) using SV total RNA isolation kits (Promega). Extracted RNA (200 ng/reaction) of each sample were utilized in the ELISA assay and quantitated with the m^6^A standard curves.

### 4.7. N^6^-Methyladenosine RNA immunoprecipitation (MeRIP) and RT-qPCR

After treatments, total RNA was extracted from cells of cell lines using SV total RNA isolation kits (Promega). MeRIP was performed using the Magna MeRIP m^6^A kit (Cat. # 17-10499, EMD Millipore, Billerica, MA, USA), as described in previous studies [9, 52] and per kit instructions. Briefly, equal amounts of total RNA (300 μg in 1 μg/μl aliquots) were fragmented and immunoprecipitated. Equal amounts RNA input (fragmented RNA; 100 ng) and MeRIP RNA (equal to 100 ng input) from cell extract samples were amplified by reverse transcription quantitative polymerase chain reaction (RT-qPCR) with the QuantiTect SYBR Green RT-PCR kit (Qiagen, Germantown, MD, USA), coupling to the MyiQ Real-Time PCR detection system, as described previously [9, 77]. To detect the m^6^A at codon 273 of p53, a c-273 fragment (95-bp, codons 249-280; accession number BC003596.1) in the region of human *TP53* mRNA (was generated by using the upstream primer (5´-AGGCCCATCCTCACCATCAT-3´) and downstream primer (5´-CTCCCAGGACAGGCACAAAC-3´). MeRIP-positive control RNA was generated using MeRIP primers human EEF1A1 (accession# NM_001402): forward primer (5´-CGGTCTCAGAACTGTTTGTTTC-3´) and reverse primer (5´-AAACCAAAGTGGTCCACAAA-3´) to amplify the methylated region (stop codon). MeRIP-negative control RNA was generated using MeRIP primers human EEF1A1: forward primer (5´-GGATGGAAAGTCACCCGTAAG-3´) and reverse primer (5´-TTGTCAGTTGGACGAGTTGG-3´). During RT-PCR reactions, cDNA synthesis was conducted at 50 °C for 10 min; polymerase was then inactivated at 95 °C for 1 min, and 40 cycles were run from denature (95 °C, 10 sec) to anneal (60 °C, 30 sec). All samples were analyzed in triplicate, repeated at least two times.

### 4.8. RNA-binding protein pull-down

It was carried out using Smart-RNA-Pull^TM^ RNA pull-down kit (Catalog#IF9608 Engibody, Dover, DE) per manufacturer’s introduction and previously described [78, 79]. After treatments, MDA-MB-468 cells (TP53 R273H) lysed in NP40 cell lysis buffer containing protease inhibitors (Biosource, Camarillo, CA) to extract total cellular proteins. Briefly, 5’-Biotin-RNA oligonucleotides (biotin-oligos) containing m^6^A or adenosine (50 pmol per reaction) were immobilized onto 50 μl streptavidin magnetic beads in protein-RNA binding buffer (20 mM Tris, 200 mM NaCl, 6 mM EDTA, 5 mM potassium fluoride, 5 mM b-glycerophosphate, 2 mg/mL aprotinin at pH 7.5) at 28°C for 60 min. Biotin-streptavidin oligo beads were then incubated with 100 μg total cellular proteins extracted from MBA-MB-468 cells in 100 μl binding buffer, at 4°C overnight. RNA-protein complex-containing beads were washed three times with wash buffer. RNA-protein complexes (or RBPs) were boiled in SDS loading buffer (100 μl) and then stored at -20 °C for further assays. The RBP pull-down was performed in triplicate for each treatment condition and repeated twice to collect enough amount of RBPs for proteomics and other analyses. Total cell proteins (input, 33 μg/lane) and RBP complexes (10 μl) were separated under denaturing conditions on 4-12% SDS-polyacrylamide Tris-glycine, and subjected to silver staining (Pierce Silver Stain kit, Catalog#24612, Thermo Fisher Scientific) according to the manufacturer’s instructions. All 5’-biotin RNA oligos for p53R273H (Table 1), were synthesized and HPLC purified by GenScript (Piscataway, NJ, USA).

### 4.9. LC-MS/MS proteomics analysis of RNA-binding proteins

It was performed as previously described [78, 80]. Extracted proteins (10 μg, inputs) or the elutes of RBPs (equal amount to inputs) of pooled samples (triplicate) were resolved on SDS-PAGE, and then stained with Imperial Protein Stain. The gel lanes were pieced and digested with Gel Tryptic Digestion kit (Thermo Scientific). The digested peptides were vacuum-dried and resolved in the LC/MS grade water with 0.1% (v/v) formic acid, followed by untargeted discovery proteomics analysis. This LC-MS/MS analysis was carried out using an Ultimate 3000 RSLCnano system connected to an Orbitrap Exploris 480 mass spectrometer. The digested peptides (5.0 μl) were loaded onto a trap column (PepMap C18, 2 cm × 100 μm, 100 Å) at a flow rate of 20 μl/min using 0.1% formic acid, and separated on an analytical column (EasySpray 50 cm × 75 μm, C18 1.9 μm, 100 Å) with a flow rate of 300 nl/min with a linear gradient of 5 to 45% solvent B (100% ACN, 0.1% formic acid) over a 120 min gradient. Both precursor and fragment ions were acquired in the Orbitrap mass analyzer. Precursor ions were acquired in m/z range of 375-1500 with a resolution of 120,000 (at m/z 200). Precursor fragmentation was carried out using the higher-energy collisional dissociation method using normalized collision energy (NCE) of 32. The fragment ions were acquired at a resolution of 150,000 (at m/z 200). The scans were arranged in top-speed method with 3 sec cycle time between MS and MS/MS. Ion transfer capillary voltage were maintained at 2.1 kV. The raw data files were processed in Proteome Discoverer v3.3 (Thermo Fisher Scientific), with peptide identification performed using the CHIMISTRY search engine against a species-specific FASTA database (Human sapiens, version 2026-01-28, taxonomy ID 9606) and the inferys_4.7.0_fragmentation prediction model. Cysteine alkylation was set as a fixed modification. Phosphorylation on serine\threonine\tyrosine residues, and deamidation of asparagine residues were selected as variable modifications.

### 4.10. Quantitative ELISA of RNA binding proteins

This analysis was developed by our group, based on YTHDF2 RNA-protein interaction [45, 60] and chemiluminescent sandwich ELISA (ThermoFisher Scientific). The protein A coated 96-well plates (catalog No. PI15154, Fisher Scientific, USA) were blacked with 200 μl of blacking buffer (10 mM-50 mM Tris-HCl, pH 7.4) at 24°C for 30 min and then incubated with YTHDF2 antibody (1 μg/ml in block buffer 100 μl/well) or other antibodies of RNA-binding proteins for 120 min. After washing 3 times with 200 μl TBST (0.05% Tween-20 in TBS), the plates were blocked and then incubated with human YTHDF2 protein (MW, 69.1 kDa, catalog No. HY-P702576, MedChemExpress, Monmouth Junction, NJ, USA) or 50 μg of protein extracts of samples (100 μl of block buffer) at 4°C overnight. After wash, the plates were incubated with biotinylated RNA for m^6^A-YTHDF2 motif or m^6^A-p53R273H (5 pmol in TBST binding buffer) at 4°C overnight and incubated 1 h at RT. The plates were washed three times with 200 μl/well TBST, and incubated with horseradish peroxidase-conjugated streptavidin in block buffer (1:20,000 dilution, 100 μl/well) for 1 h at 24 °C. Plates were washed three times with 200 μl/well TBST, and 100 μl/well of a femto-chemiluminescent substrate was added and luminescence was measured. Biotinylated oligonucleotides of m^6^A-YTHDF2, YTHDF2, p53R273H and wt-p53 (Table 1) were used as positive and negative controls to m^6^A-RNA binding specificity. YTHDF motif (5 pmol) with YTHDF protein (14.5 μM) served as nonspecific binding for calculation. The protein-RNA interactions, YTHD2 with p53 m^6^A-R273H RNA motif and YTHDF2 with m^6^A-YTHDF2 RNA motifs, are fitted in nonlinear regression with allosteric sigmoidal, similar to Michaelis-Menten equation. All 5’-biotin RNA oligos for p53 and YTHDF2 (Table 1) were synthesized and HPLC purified by GenScript (Piscataway, NJ, USA). Antibodies for RBPs were purchased from commercial resources (Table 2).

### 4.11. Western blot analysis

Western blotting was carried out as described previously [12, 14, 16, 73]. Briefly, cells or tissue homogenates were lysed in NP40 cell lysis buffer containing protease inhibitors (Biosource, Camarillo, CA) to extract total cellular proteins following these treatments. Equal amounts of proteins (50 μg/lane) were resolved by using 4-12% gradient SDS-PAGE (Life Technologies). The nitrocellulose-membrane blots transferred were blocked in the StartingBlock Blocking buffer (proprietary protein formulation in 0.05% Tween-20, 20 mM phosphate-buffered saline, pH 7.5 (PBST), Therm Fisher), and then incubated with each one of the primary antibodies (1:1000 or 1:2000 dilution), at 4 °C overnight. These blots were incubated with corresponding horseradish peroxidase–conjugated secondary antibodies (1:5,000 dilution) and detected using SuperSignal West Femto substrate (Thermo Fisher Scientific) and ChemiDoc MP imaging system (Bio-Rad, Hercules, CA, USA). Glyceraldehyde-3-phosphate dehydrogenase (GAPDH) was used as a loading control for cellular protein. Antibodies against human p53 phosphorylated at Ser15 were purchased from Cell Signaling Technology (Danvers, MA). Antibodies for p21, Bax, p53, and GAPDH were obtained from Santa Cruz Biotechnology (Dallas, TX). Relative protein levels were calculated from optical density values for each protein band using the ImageJ program (https://imagej.net/ij/), normalized against those for GAPDH from three separate blots.

### 4.12. Animal studies in tumor-bearing mice

All animal experiments were approved by the Institutional Animal Care and Use Committee, University of Louisiana at Monroe (ULM; protocol# 23MAR-YYL-01, approved 21 March 2023), and were carried out in strict accordance with good animal practice as defined by NIH guidelines. Athymic nude mice (Foxn1^nu^/Foxn1^+^, 7-9 weeks, female and males) were purchased from Envigo (Indianapolis, IN) and maintained in the vivarium at ULM. Animal studies were conducted as described previously [12, 14, 16]. Briefly, cell suspension of WiDr (5-7 passages, 2.5 × 10^6^cells in 40 μL/each) was subcutaneously injected into the left flank of the mice. Based on record covariates (IDs alongside baseline tumor volume, body weight) and balance across groups, mice with tumors (∼5 mm in diameter) were randomly allotted into three groups (6 mice/group, 1/2 male and 1/2 female) to start treatments with saline, oxaliplatin, oxaliplatin plus neplanocin A. For treatments, Oxaliplatin (Oxa, 2.0 mg/kg, once every 6 days) was administered intraperitoneally alone (mice bearing WiDr tumors or combined with neplanocin A (NPC, 1.0 mg/kg once every 3 days) for 38 days. Mice were monitored by measuring tumor sizes, body weights, and clinical observations, twice a week, and the records were maintained blinding and concealment utile the end of treatments. Mice were sacrificed following the proved protocol once completion of treatments or tumor size larger than 20 mm diameter (one male in saline at day 28 and one male in Oxa treatment at day 30). Tumors and other tissues were dissected and stored at -80 °C for further analyses.

### 4.13. Immunohistochemistry

Immunocytochemistry assessments were accomplished as described previously [12, 14]. Microsections (5 μm) of tumors were prepared and stained with hematoxylin and eosin (H&E) by AML Laboratories (St. Augustine, FL) and further characterized by a pathologist. Antigens were retrieved in steaming sodium citrate buffers (10 mM, 0.05% Tween-20, pH 6.0). After blocking with 5% goat serum in PBS, slides were incubated with primary antibodies or conjugated antibodies (1:100) in blocking solution, at 4°C overnight. For detection of colon CSCs, the blocked slides were incubated with CD44v6 Alexa-Fluor 488-conjugated antibody (2F10; mouse IgG1; purchased from R&D Systems, Minneapolis, MN) and CD133/2 APC-conjugated antibody (293C3, mouse IgG2b; purchased from Miltenyi Biotec, San Diego, CA) (1:100). Tumor phosphorylated p53 (pp53), p21, YTHDF2 and CCARs were recognized by each primary antibody. Corresponding Alexa Fluor 488-conjugated anti-mouse IgG and Alexa Fluor 555-conjugated anti-rabbit IgG (1:1000) were applied for further incubation to recognize the corresponding primary antibodies. After washing, cell nuclei were counterstained with DAPI (4̍, 6-diamidino-2-phenylindole) in mounting solution (Vector laboratories, Burlingame, CA, USA). Images (200× magnification) were captured using the EVOS FL cell imaging system with color CCD camera (Life Technologies, Grand Island, NY). Images (200× magnification) were captured using the EVOS FL cell imaging system with color CCD camera (Life Technologies, Grand Island, NY). Alexa Fluor 488-conjugated anti-mouse IgG and Alexa Fluor 555-conjugated anti-rabbit IgG were purchased from Thermo Fisher Scientific. The numbers of colon CSCs (CD44v6^+^/CD133^+^) or the relative levels of proteins in tumor cells were analyzed against total tumor cells (DAPI^+^) using ImageJ program (https://ij.imjoy.io/).

### 4.14. Data analysis

All experiments in cell models were performed in triplicate and repeated twice unless otherwise stated. Data are expressed as mean ± SD. One-way or two-way ANOVA was used for multiple group comparisons, as appropriate, followed by Tukey’s multiple comparisons test. Statistical analyses were performed using Prism v10 (GraphPad, San Diego, CA, USA). A *p*-value < 0.05 was considered statistically significant.

## Supporting information

BioRxiv-Liu

## Supplementary Materials

The supplementary information includes Figures S1–S7 and Table 1-2 referenced in the main text and is submitted as a separate file.

## Author Contributions

Y.L., M.A, S.M., L.K., Z.L. and K.S. designed research; M.A.,S.M, Y.L., X.G, X.H, L.K., Z.L., M.M. and K.S performed experiments and analyzed data; Y.L, and L.K supervised this work; MA, S.M., Y.L. and L.K. wrote the main manuscript text and prepared figures; All authors reviewed the manuscript. All authors have read and agreed to the published version of the manuscript.

## Institutional Review Board Statement

All animal experiments were approved by the Institutional Animal Care and Use Committee, University of Louisiana at Monroe (AWA #A3641-01, protocol# 23MAR-YYL-01, approved 21 March 2023) and were carried out in strict accordance with good animal practice as defined by NIH guidelines.

## Informed Consent Statement

Not applicable.

## Data Availability Statement

The proteomic data are publicly available within the article and have been deposited to the ProteomeXchange Consortium via the PRIDE partner repository with the dataset identifier PXD087987 and 10.6019/PXD087987.

## Acknowledgments

Proteomics analysis was performed by the Center for Redox Biology and Cardiovascular Disease at LSU Health Shreveport (supported by an Institutional Development Award (IDeA) from the National Institutes of General Medical Sciences of the NIH under grant number GM121307), and by the Redox Molecular Signaling Core //Research Resource Identifiers (#RRID):SCR_024778. We thank Katarzyna Michalak in Biomedical Affairs and Research, Edward Via College of Osteopathic Medicine for technical assistance.

