## Supplementary material for "RNA m^6^A Methylation at the Mutant Codon Regulates Drug Resistance of Missense p53 Proteins via YTHDF2 over CCAR2": BioRxiv-Liu: Supplementary Materials.pptx

### Slide 1
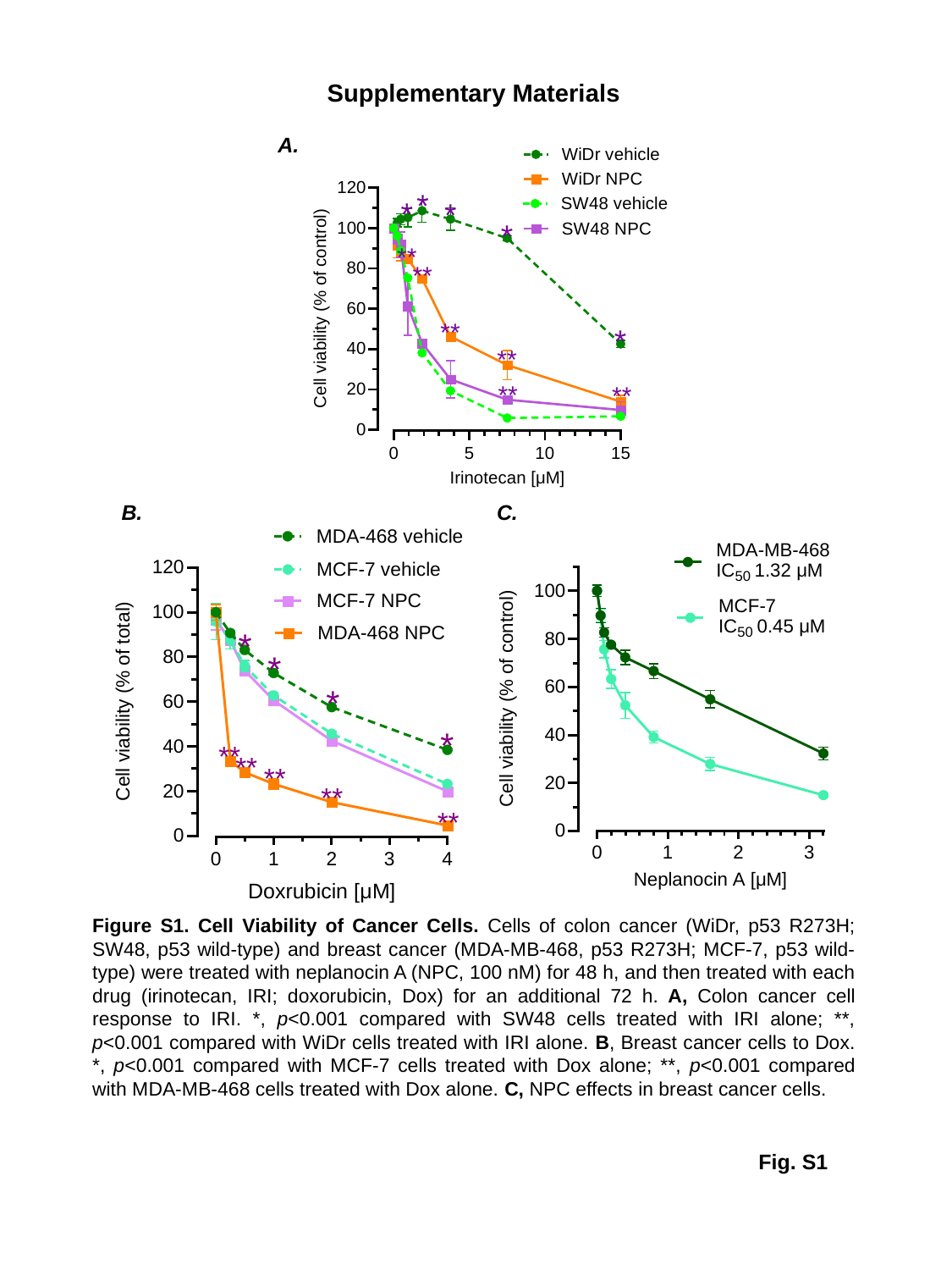

Supplementary Materials
A.
B. C.
Figure S1. Cell Viability of Cancer Cells. Cells of colon cancer (WiDr, p53 R273H; SW48, p53 wild-type) and breast cancer (MDA-MB-468, p53 R273H; MCF-7, p53 wild-type) were treated with neplanocin A (NPC, 100 nM) for 48 h, and then treated with each drug (irinotecan, IRI; doxorubicin, Dox) for an additional 72 h. A, Colon cancer cell response to IRI. *, p<0.001 compared with SW48 cells treated with IRI alone; **, p<0.001 compared with WiDr cells treated with IRI alone. B, Breast cancer cells to Dox. *, p<0.001 compared with MCF-7 cells treated with Dox alone; **, p<0.001 compared with MDA-MB-468 cells treated with Dox alone. C, NPC effects in breast cancer cells.
Fig. S1

### Slide 2
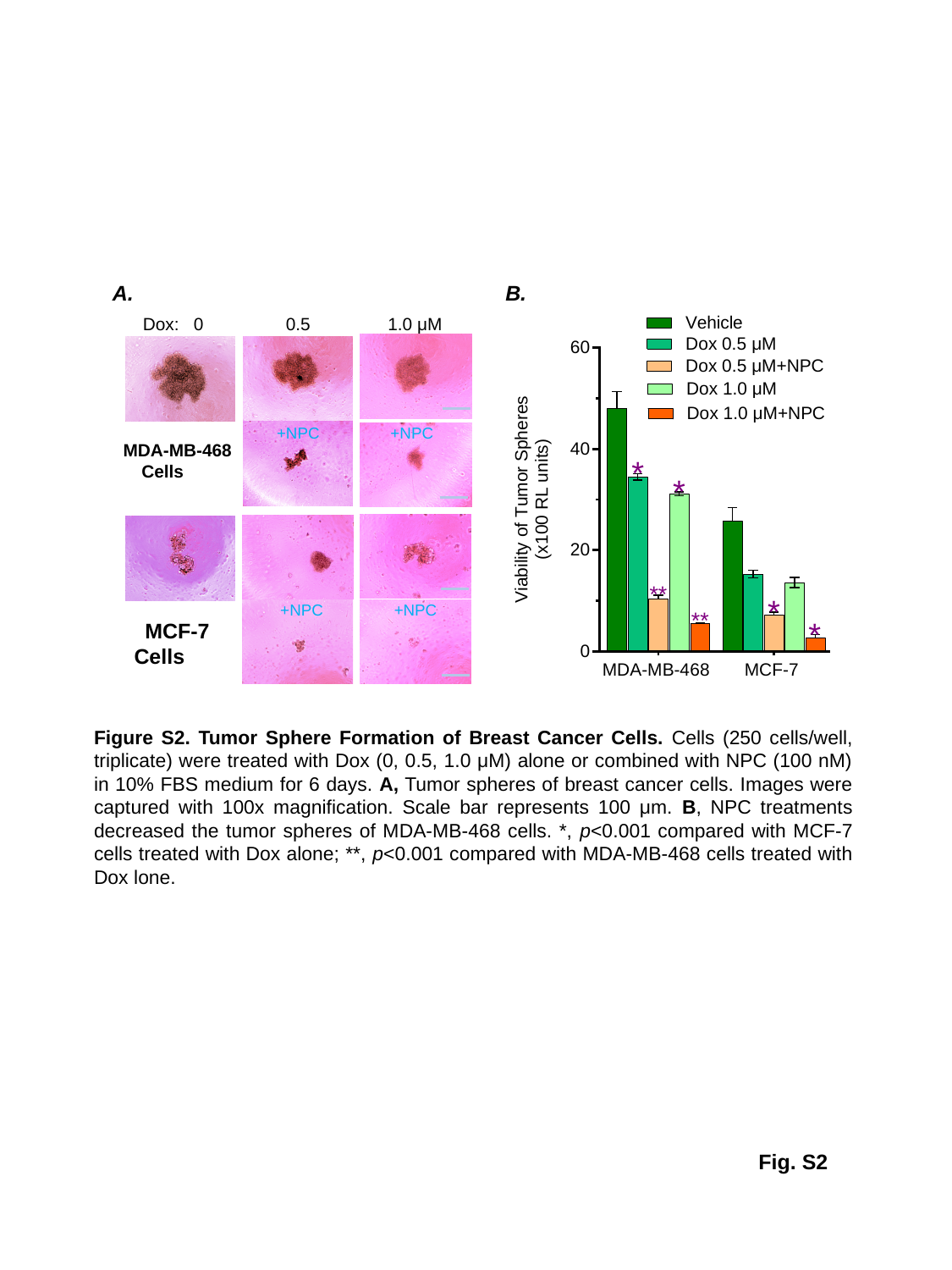

A. B.
Dox: 0 0.5 1.0 μM
+NPC +NPC
MDA-MB-468
Cells
+NPC +NPC
MCF-7 Cells
Figure S2. Tumor Sphere Formation of Breast Cancer Cells. Cells (250 cells/well, triplicate) were treated with Dox (0, 0.5, 1.0 μM) alone or combined with NPC (100 nM) in 10% FBS medium for 6 days. A, Tumor spheres of breast cancer cells. Images were captured with 100x magnification. Scale bar represents 100 μm. B, NPC treatments decreased the tumor spheres of MDA-MB-468 cells. *, p<0.001 compared with MCF-7 cells treated with Dox alone; **, p<0.001 compared with MDA-MB-468 cells treated with Dox lone.
Fig. S2

### Slide 3
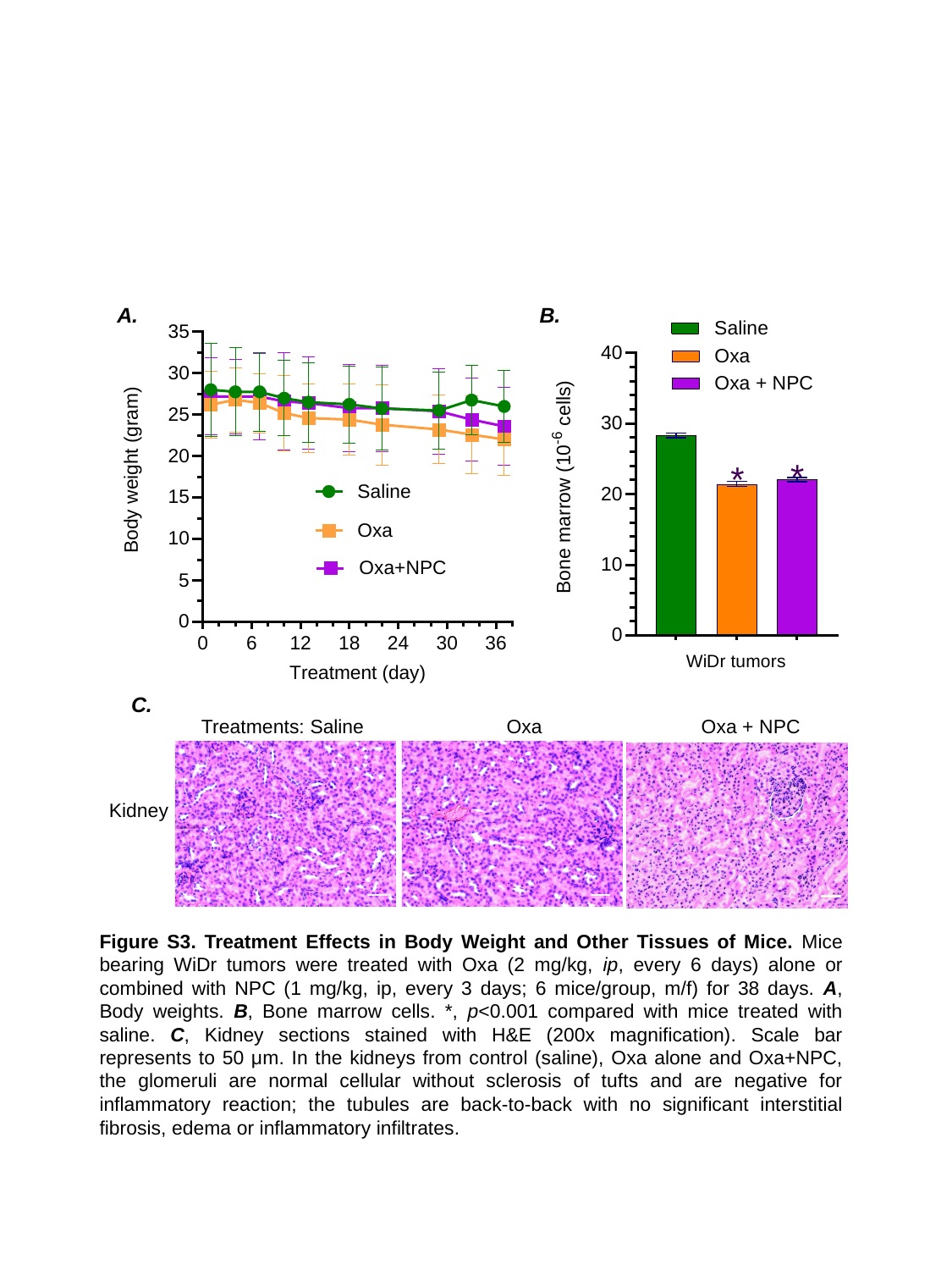

A. B.
C.
Treatments: Saline Oxa Oxa + NPC
Kidney
Figure S3. Treatment Effects in Body Weight and Other Tissues of Mice. Mice bearing WiDr tumors were treated with Oxa (2 mg/kg, ip, every 6 days) alone or combined with NPC (1 mg/kg, ip, every 3 days; 6 mice/group, m/f) for 38 days. A, Body weights. B, Bone marrow cells. *, p<0.001 compared with mice treated with saline. C, Kidney sections stained with H&E (200x magnification). Scale bar represents to 50 μm. In the kidneys from control (saline), Oxa alone and Oxa+NPC, the glomeruli are normal cellular without sclerosis of tufts and are negative for inflammatory reaction; the tubules are back-to-back with no significant interstitial fibrosis, edema or inflammatory infiltrates.

### Slide 4
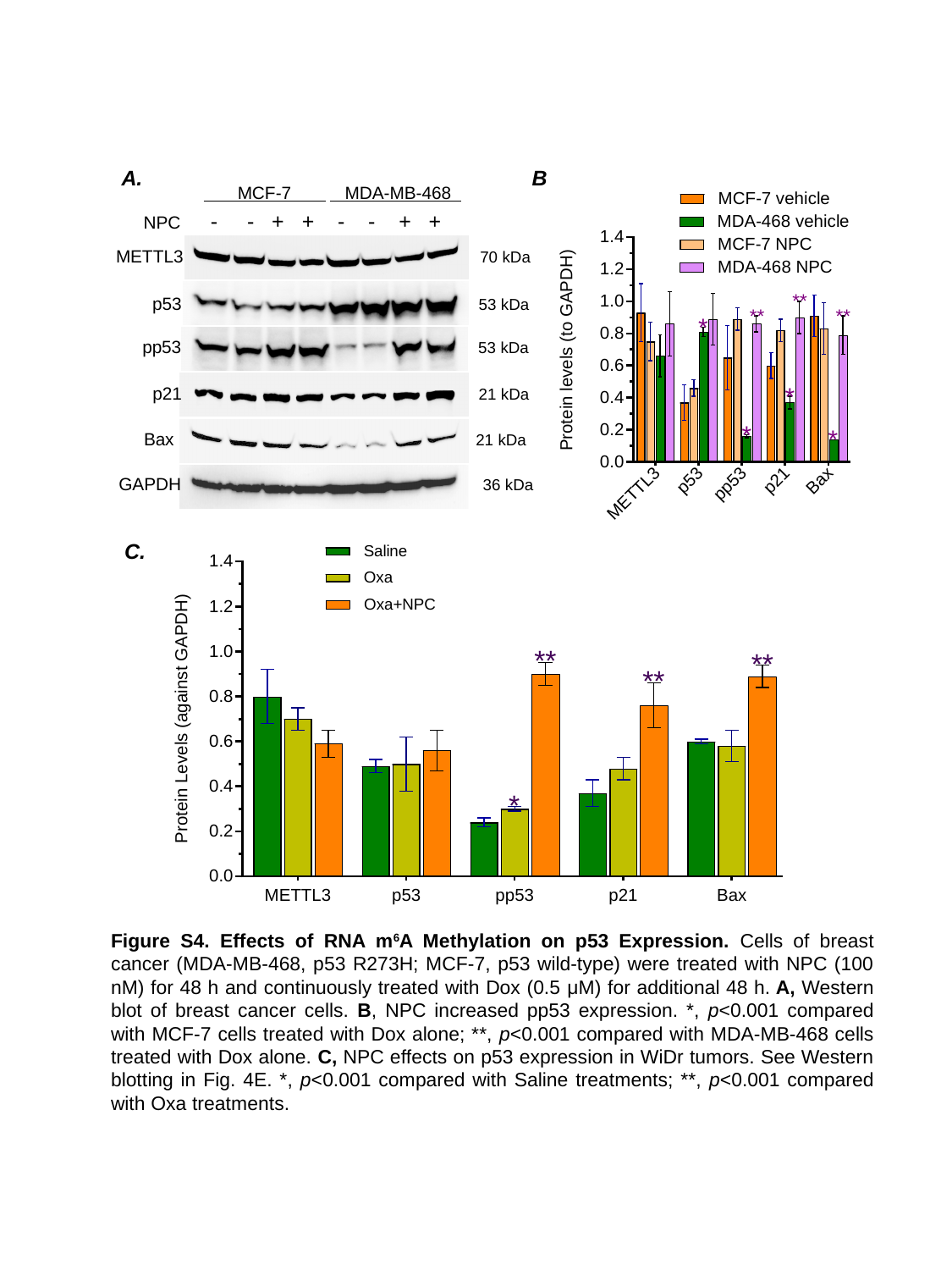

A. B
 MCF-7 MDA-MB-468
NPC - - + + - - + +
METTL3 70 kDa
p53 53 kDa
pp53 53 kDa
p21 21 kDa
Bax 21 kDa
GAPDH 36 kDa
C.
Figure S4. Effects of RNA m^6^A Methylation on p53 Expression. Cells of breast cancer (MDA-MB-468, p53 R273H; MCF-7, p53 wild-type) were treated with NPC (100 nM) for 48 h and continuously treated with Dox (0.5 μM) for additional 48 h. A, Western blot of breast cancer cells. B, NPC increased pp53 expression. *, p<0.001 compared with MCF-7 cells treated with Dox alone; **, p<0.001 compared with MDA-MB-468 cells treated with Dox alone. C, NPC effects on p53 expression in WiDr tumors. See Western blotting in Fig. 4E. *, p<0.001 compared with Saline treatments; **, p<0.001 compared with Oxa treatments.

### Slide 5
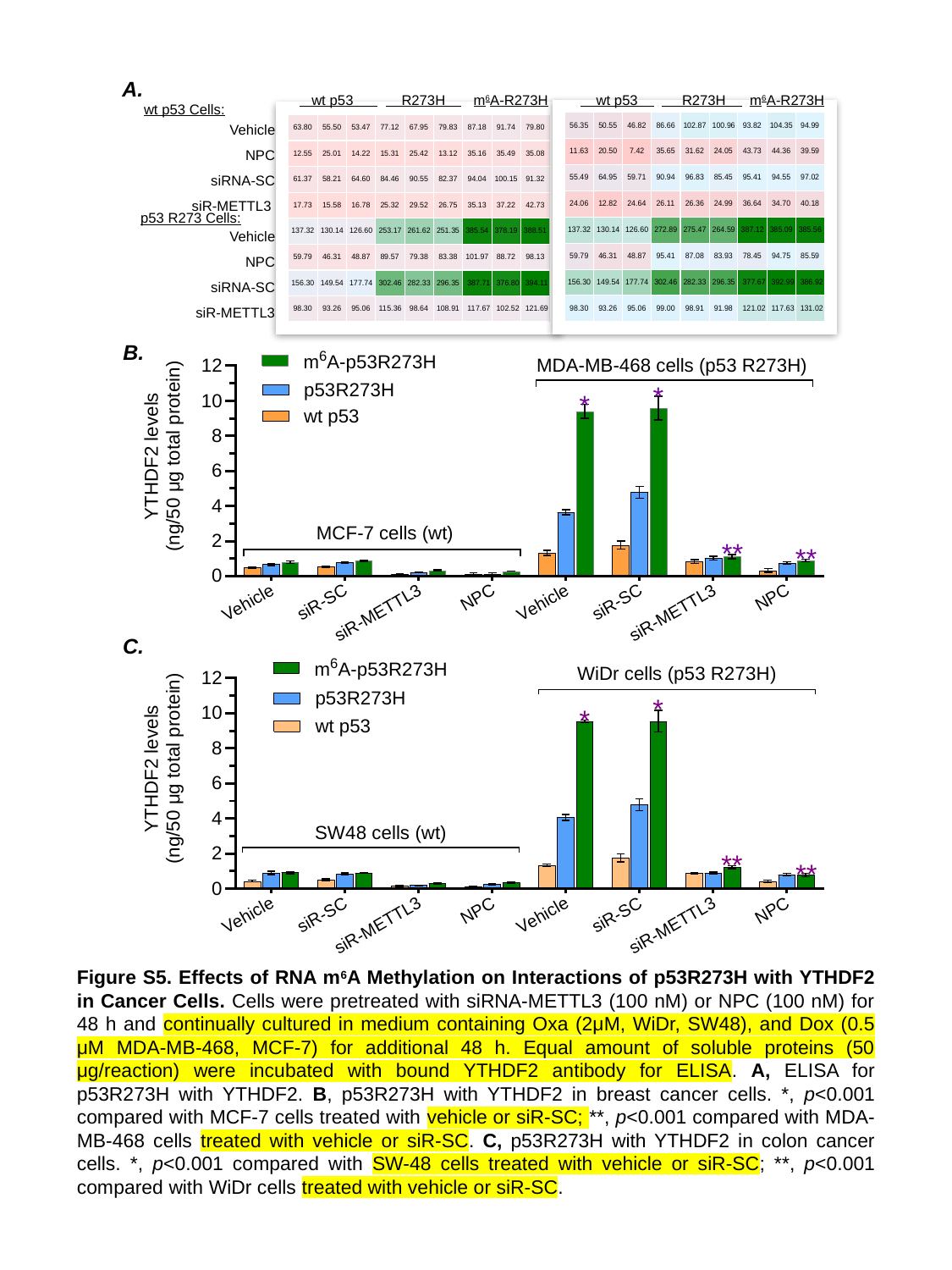

A.
 wt p53 R273H m^6^A-R273H wt p53 R273H m^6^A-R273H
wt p53 Cells:
Vehicle
NPC
siRNA-SC
siR-METTL3
Vehicle
NPC
siRNA-SC
siR-METTL3
p53 R273 Cells:
B.
C.
Figure S5. Effects of RNA m^6^A Methylation on Interactions of p53R273H with YTHDF2 in Cancer Cells. Cells were pretreated with siRNA-METTL3 (100 nM) or NPC (100 nM) for 48 h and continually cultured in medium containing Oxa (2μM, WiDr, SW48), and Dox (0.5 μM MDA-MB-468, MCF-7) for additional 48 h. Equal amount of soluble proteins (50 μg/reaction) were incubated with bound YTHDF2 antibody for ELISA. A, ELISA for p53R273H with YTHDF2. B, p53R273H with YTHDF2 in breast cancer cells. *, p<0.001 compared with MCF-7 cells treated with vehicle or siR-SC; **, p<0.001 compared with MDA-MB-468 cells treated with vehicle or siR-SC. C, p53R273H with YTHDF2 in colon cancer cells. *, p<0.001 compared with SW-48 cells treated with vehicle or siR-SC; **, p<0.001 compared with WiDr cells treated with vehicle or siR-SC.

### Slide 6
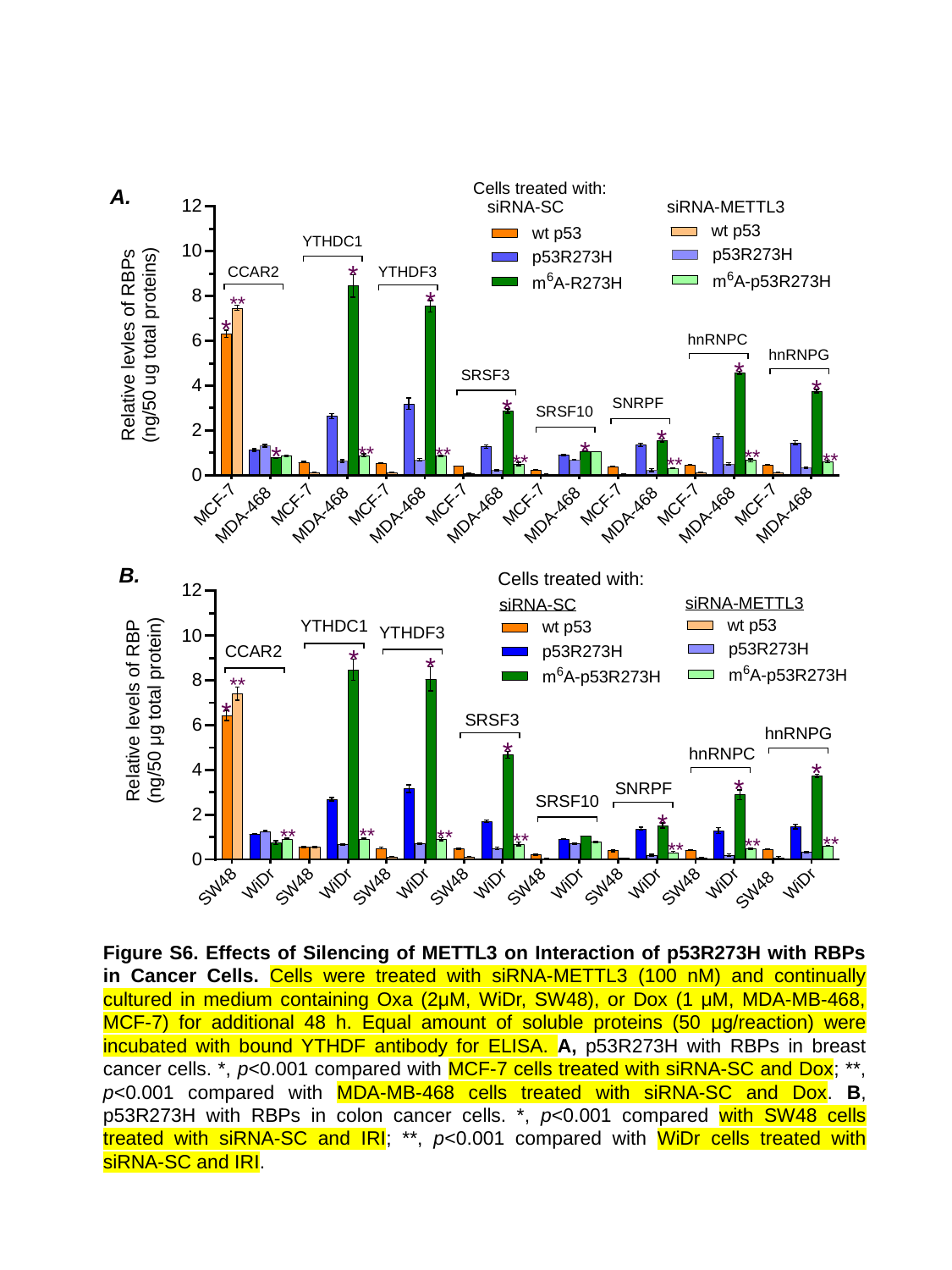

A.
B.
Figure S6. Effects of Silencing of METTL3 on Interaction of p53R273H with RBPs in Cancer Cells. Cells were treated with siRNA-METTL3 (100 nM) and continually cultured in medium containing Oxa (2μM, WiDr, SW48), or Dox (1 μM, MDA-MB-468, MCF-7) for additional 48 h. Equal amount of soluble proteins (50 μg/reaction) were incubated with bound YTHDF antibody for ELISA. A, p53R273H with RBPs in breast cancer cells. *, p<0.001 compared with MCF-7 cells treated with siRNA-SC and Dox; **, p<0.001 compared with MDA-MB-468 cells treated with siRNA-SC and Dox. B, p53R273H with RBPs in colon cancer cells. *, p<0.001 compared with SW48 cells treated with siRNA-SC and IRI; **, p<0.001 compared with WiDr cells treated with siRNA-SC and IRI.

### Slide 7
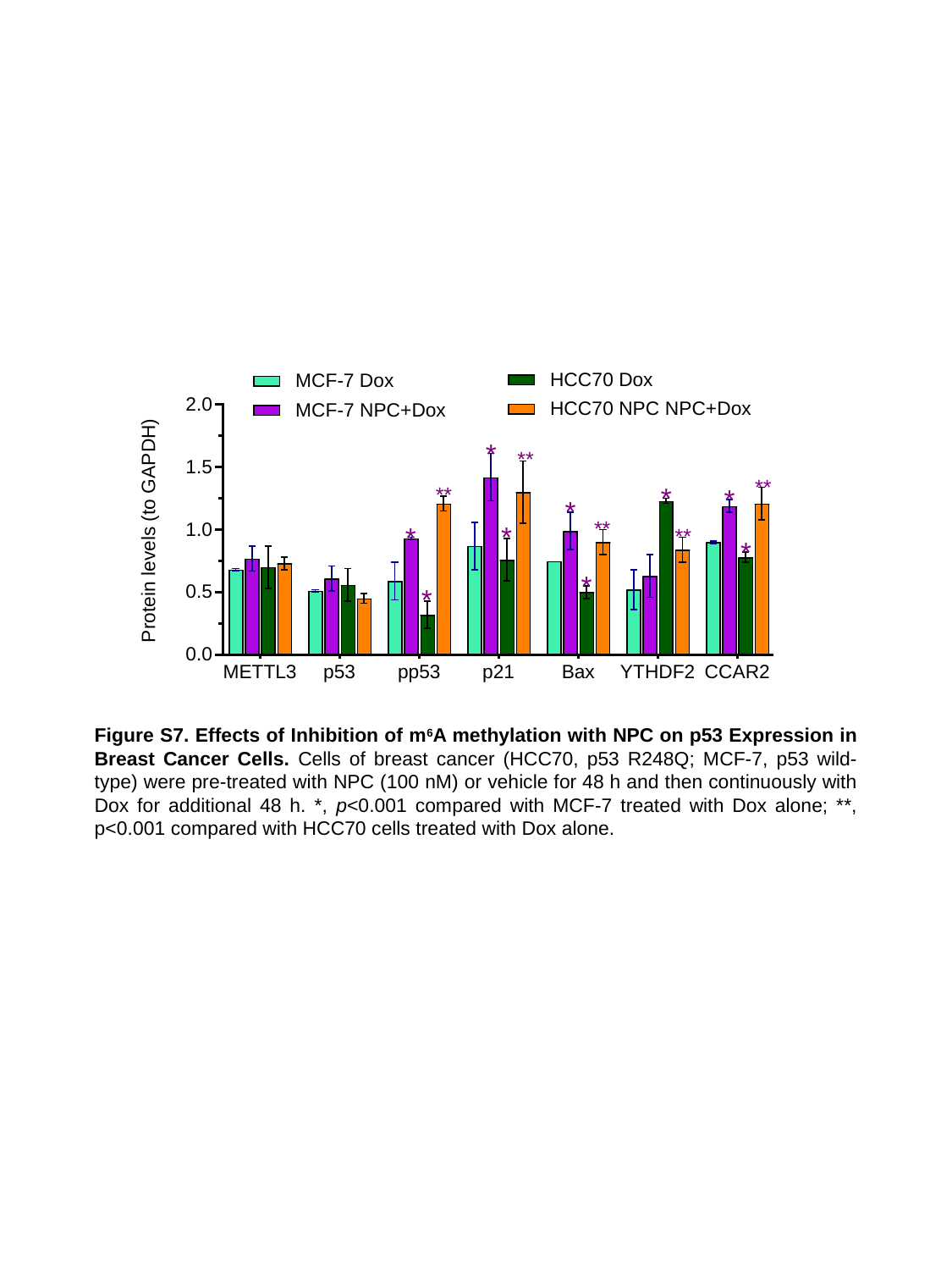

Figure S7. Effects of Inhibition of m^6^A methylation with NPC on p53 Expression in Breast Cancer Cells. Cells of breast cancer (HCC70, p53 R248Q; MCF-7, p53 wild-type) were pre-treated with NPC (100 nM) or vehicle for 48 h and then continuously with Dox for additional 48 h. *, p<0.001 compared with MCF-7 treated with Dox alone; **, p<0.001 compared with HCC70 cells treated with Dox alone.

### Slide 8
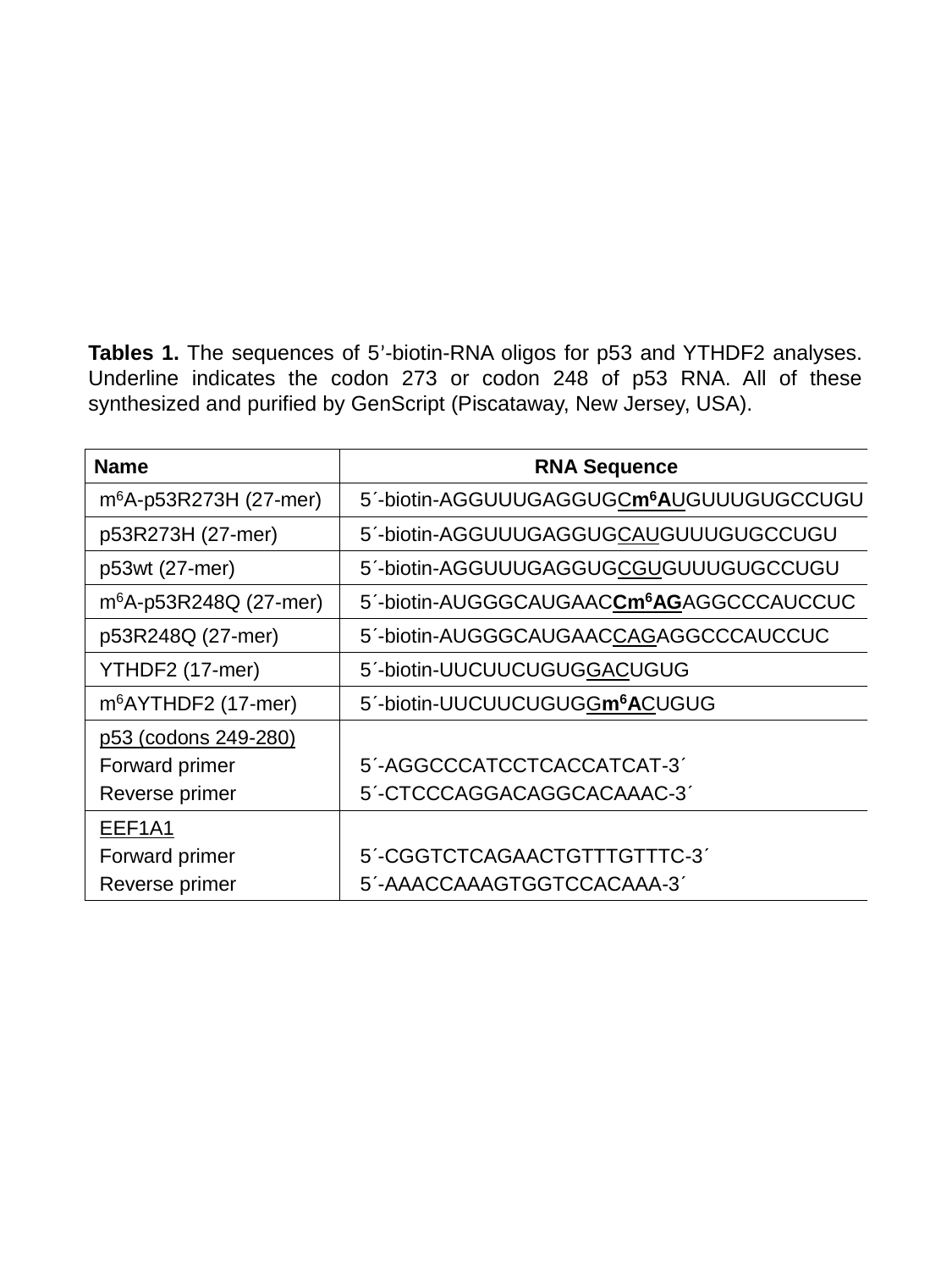

Tables 1. The sequences of 5’-biotin-RNA oligos for p53 and YTHDF2 analyses. Underline indicates the codon 273 or codon 248 of p53 RNA. All of these synthesized and purified by GenScript (Piscataway, New Jersey, USA).

### Slide 9
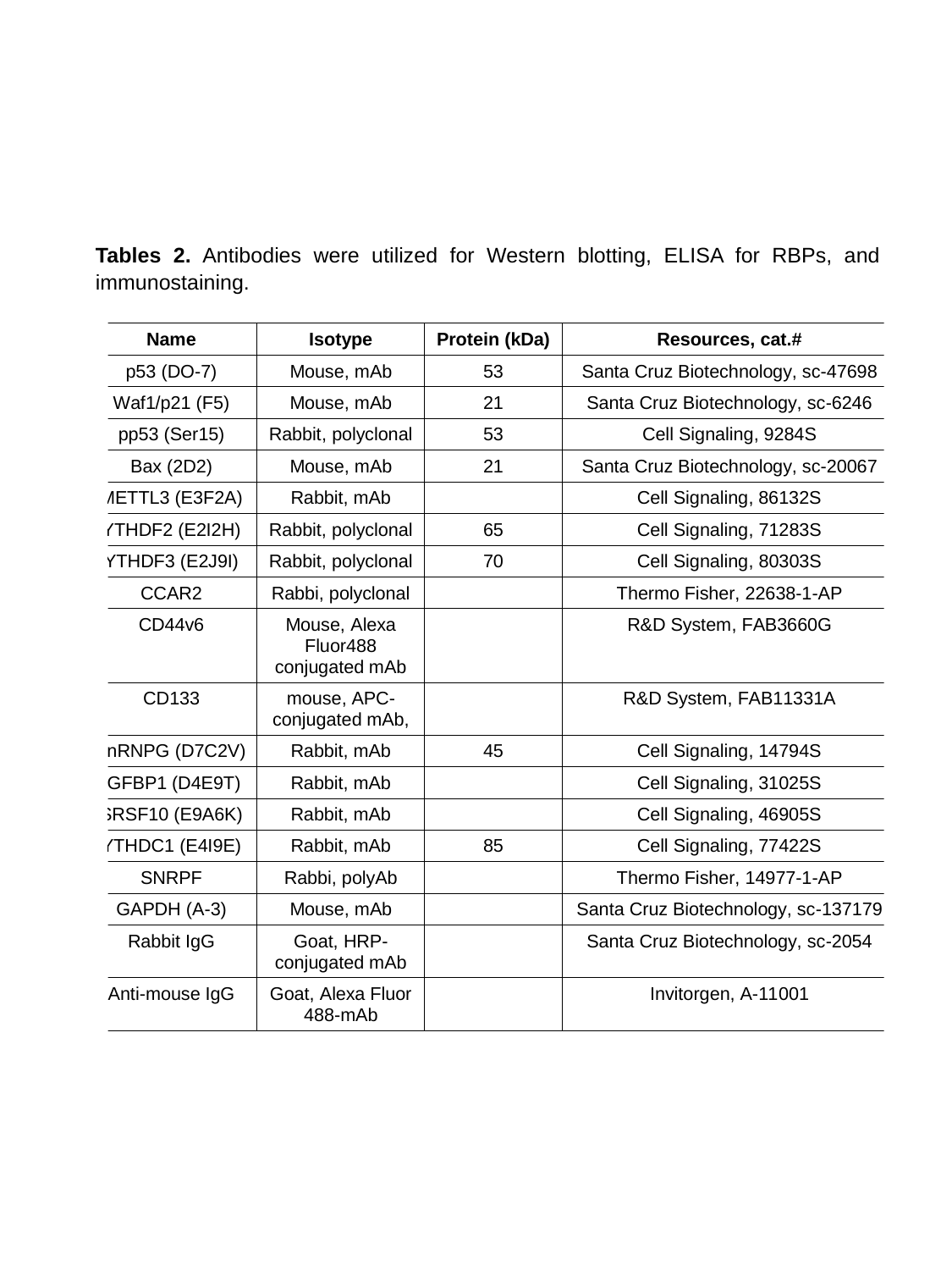

Tables 2. Antibodies were utilized for Western blotting, ELISA for RBPs, and immunostaining.
